# Dynamic Functional Connectivity within the Cognitive Control Network in Autism Spectrum Disorder

**DOI:** 10.64898/2026.12.23.776314

**Authors:** Ridhi Pal, Ahmad Abu-Akel, Carmel Mevorach

**Author notes:** Corresponding Author: Carmel Mevorach.

## Abstract

**Background:** Autism is frequently associated with difficulties in cognitive control – the ability to flexibly regulate attention and behaviour in response to varying environmental demands. Although cognitive control is a broad construct, a useful conceptualisation distinguishes between proactive and reactive modes of control. Autistic individuals may exhibit a propensity towards proactive distractor suppression (proactive cognitive control), subserved by the left intraparietal sulcus (IPS), while exhibiting difficulty reorienting attention (reactive cognitive control), subserved by the right anterior temporoparietal junction (raTPJ). Efficient control, however, depends on dynamic, moment-to-moment communication between regions supporting these mechanisms. Hence, this study examined the dynamic functional connectivity (dFC) between brain regions supporting proactive and reactive control, as a window into the network-level dynamics of atypical cognitive control in autism.

**Methods:** Using resting-state fMRI, we examined dFC between the Left IPS and raTPJ in autistic and neurotypical individuals. A sliding-window approach was initially applied to two datasets from the Autism Brain Imaging Data Exchange (ABIDE) repository, with a third subsequently added to assess the robustness of findings in a larger cohort. Three connectivity states (negative, uncorrelated and positive) were characterised using three metrics (proportion of windows, dwell time, and probability of transition). These metrics were examined in relation to autism trait severity, measured by the Social Responsiveness Scores (SRS).

**Results:** Greater proportion of windows in and higher transition probabilities to the positive connectivity state significantly predicted higher SRS scores. Conversely, higher transition probabilities to the uncorrelated state predicted lower SRS scores in autistic participants. These patterns remained consistent after incorporating the third dataset.

**Limitations:** The limited theoretical basis for selecting sliding-window parameters challenges cross-study comparability. Differences in scanning protocols across datasets may have introduced heterogeneity.

**Conclusion:** Excessive positive coupling between regions supporting proactive and reactive control is associated with greater autistic trait severity and may reflect reduced network flexibility. Conversely, dynamic decoupling is associated with reduced autistic trait severity. Atypical temporal coordination between these control mechanisms may provide a network-level account of attentional control biases and challenges in autism.

## BACKGROUND

Autism is increasingly recognized not only as a condition of altered social communication and restricted and repetitive behavioural patterns (American Psychiatric Association, 2013), but also as one marked by challenges in cognitive control – the capacity to flexibly regulate attention and behaviour in response to changing environmental demands (Keehn et al., 2013; Dawson et al., 2004). In particular, autistic individuals may exhibit atypical attention specifically in social contexts, such as reduced attentional selection of social stimuli, including faces (Pelphrey et al., 2002; Chen & Yoon, 2011). Importantly, difficulties in attentional control have been linked to challenges in social interactions and social anhedonia, suggesting that difficulties in selecting and maintaining goal-relevant social information may contribute to poor social functioning (Tully et al., 2014). Consistent with this association, the processing of conflicting social stimuli, which places demands on attentional control, has been shown to involve differential recruitment of brain regions supporting attention control in autistic relative to neurotypical individuals (Dichter & Belger, 2007). Together, these findings underscore the relevance of attentional control processes to understanding social difficulties in autism.

The Dual Mechanisms of Control (DMC) framework (Braver et al., 2007; Braver et al., 2009) provides a useful theoretical lens for understanding cognitive control through two distinct processes: proactive control – the anticipatory maintenance of goal-relevant information prior to cognitively demanding events, and reactive control – the brief, stimulus-driven engagement of control as needed (Braver, 2012). Reinterpreting previous findings on attentional differences in autism within this framework may help delineate the specific modes of cognitive control implicated in autism. Studies highlighting difficulties in shifting attention (Keehn et al., 2013) and reorienting attention following spatial cueing tasks (Landry and Parker, 2013) point to specific difficulties in reactive control processes, insofar as these processes require the adjustment of ongoing attentional priorities in response to incoming stimuli. Such difficulties appear to emerge early in development, as evidenced by the reduced ability of young autistic children to disengage attention from a central object and reorient towards a subsequently presented peripheral object (Landry & Bryson, 2004), and by findings that difficulties in attentional disengagement between 6 and12 months of age may be predictive of an autism diagnosis at 24 months (Zwaigenbaum et al., 2005).

In contrast to difficulties in attentional reorienting, evidence suggests that, in some settings, autistic individuals demonstrate a stronger tendency to suppress distractors. For example, neurotypical adults with a high expression of autistic traits were better able to ignore irrelevant conspicuous distractors (when these were known in advance) compared to those with low autistic traits, across different stimulus domains including global/local forms and face/scene processing tasks (Muller Spaniol et al., 2018). Similar findings were reported by Abu-Akel et al. (2018) where increased autistic tendency predicted better ability to ignore a constant salient distractor. Complementary evidence of efficient distractor suppression comes from visual search studies reporting that autistic individuals show smaller reaction-time costs than neurotypicals upon increasing target-distractor similarity, an advantage that appears to persist even when search displays are re-randomized to rule out memory-based strategies (O’Riordan & Plaisted, 2001; Joseph et al., 2009). Within the DMC framework, the ability to efficiently suppress distractors, particularly when these are known in advance, is consistent with a propensity towards proactive attentional control, insofar as advance knowledge of distracting information allows attentional priorities to be established before stimulus presentation.

Although the findings reviewed above suggest a propensity towards proactive distractor suppression alongside difficulties in reactive attentional reorienting, this characterisation does not fully capture the heterogeneity of cognitive control in autism. In contrast to the finding of Abu-Akel et al. (2018) and Muller Spaniol et al. (2018), Kelly et al. (2021) reported reduced proactive slowing in autism on stop-signal tasks combined with reduced sustained dorsolateral prefrontal cortex activation during anticipatory cue period, which may be indicative of diminished proactive control (see also Schmitt et al., 2018). Studies exploring aspects of reactive control also provide evidence of atypical attentional processes in autism. Findings concerning reactive attentional control are also heterogeneous, with some studies reporting comparable attentional disengagement in autistic and neurotypical children (Fischer et al., 2014; Fischer et al., 2016; Wilson and Saldaña, 2019). Thus, the expression of proactive and reactive control in autism may depend on the specific processes and contextual demands under investigation. However, it is important to note that difficulties in flexibly adjusting behaviour may not necessarily reflect diminished reactive control alone. In a probabilistic reversal learning task, for example, autistic individuals initially adapted to changes in stimulus–reward associations as quickly as neurotypical individuals but were more likely to revert to previously rewarded choices following intermittent non-reinforcement of the newly correct response (D’Cruz et al., 2013). This pattern may reflect difficulties in coordinating the proactive maintenance of updated goal-relevant information with the reactive adjustment of behaviour in response to incoming feedback.

Taken together, these findings underscore the importance of considering proactive and reactive control as interacting rather than independent mechanisms. Real-world attentional demands require flexible coordination between different control strategies rather than reliance on either mode of control alone. Within the DMC framework, proactive strategies that anticipate and prevent distractor interference interact with reactive strategies that reorient attention and resolve conflict as it arises (Braver et al., 2007; Braver et al., 2009). Efficient attentional control may therefore depend not only on the effectiveness of each mechanism but, critically, on the ability to flexibly coordinate proactive distractor suppression with reactive attentional disengagement and reorienting in response to changing environmental demands. Accordingly, both the heterogeneity of findings concerning individual control mechanisms and evidence of difficulties in flexibly maintaining and adjusting behaviour motivate an examination of how these mechanisms interact. At the neural level, such coordination presumably depends on dynamic communication between the brain regions supporting these complementary attentional control processes.

The right temporoparietal junction (rTPJ) is typically implicated in attentional reorienting processes (Corbetta et al., 2008), with studies demonstrating that transcranial magnetic stimulation over rTPJ impairs attentional shifting (Krall et al., 2016). Moreover, neuroimaging evidence from both structural connectivity mapping (Mars et al., 2012; Kubit & Jack, 2013) and activation during attention reorienting tasks (Bzdok et al., 2013; Krall et al., 2015) more specifically implicates the anterior subdivision of the right TPJ (raTPJ) in attention reorienting. Within the DMC framework, these findings provide a basis for considering the raTPJ a key neural substrate of reactive attentional control. Prior research has shown positive associations between autistic scores and rTPJ activity during attentional and gaze perception tasks (Nummenmaa et al., 2012), with activity specifically localized to rTPJ coordinates that fall within the raTPJ (von dem Hagen et al., 2011). Consistent with these findings, Abu-Akel et al. (2017) found that raTPJ activity was positively correlated with the attention-switching subscale of the AQ (Autism Spectrum Quotient), while no such association was observed for the posterior subdivision involved in mentalizing. More recently, dynamic functional connectivity states between the anterior and posterior subdivisions of the rTPJ were shown to be predictive of autistic trait expression in autistic individuals (Bravo Balsa et al., 2024), further highlighting the relevance of the raTPJ to understanding attentional control in autism.

Complementing the role of the raTPJ in reactive attentional reorienting, neuroimaging evidence implicates the left intraparietal sulcus (IPS) in distractor suppression. Specifically, the left IPS has been shown to actively downregulate responses to high-salience distractors when low-salience targets need to be selected (Mevorach et al., 2010). TMS studies have also demonstrated the involvement of the left IPS in distractor suppression (Osada et al., 2019), while online TMS applied at different timepoints suggests that the left IPS operates proactively, prior to stimulus presentation, to enable efficient distractor suppression (Mevorach et al., 2009). Together, these findings provide a theoretical and empirical basis for considering the left IPS a key neural substrate of proactive attentional control.

The evidence implicating the raTPJ and left IPS in complementary aspects of attentional control provides a neurobiological basis for investigating the coordination between reactive attentional reorienting and proactive distractor suppression. While previous research has largely focused on characterising the functioning of these mechanisms independently, examining the temporal dynamics of functional connectivity between their neural substrates may offer a complementary perspective on atypical cognitive control in autism. Specifically, atypical attentional control may reflect, at least in part, an altered balance and coordination between these complementary mechanisms rather than difficulties confined to either mechanism. Given that cognitive control mechanisms support effective social interaction by enabling individuals to flexibly shift attention, interpret social cues, and regulate responses, examining the connectivity dynamics between these regions may help elucidate how their temporal coordination relates to the severity of social difficulties in autism. Such an approach may advance our understanding of the neural basis of attentional atypicality in autism and contribute to a more dynamic, systems-level account of its cognitive phenotype.

Most previous studies investigating functional connectivity (FC) in autism have focused on static FC measures, whereby connectivity is averaged over the entire duration of the scan, and as such fail to capture temporal fluctuations in the interactions between brain regions. This limitation is particularly relevant to the study of attentional control given the dynamic nature of attentional processes and the need to flexibly coordinate different modes of control in response to changing environmental demands (Allen, Damaraju, Plis, Erhardt, Eichele, & Calhoun, 2014; Hutchison et al., 2013a).

Unlike static FC, dynamic FC (dFC) enables the investigation of temporal fluctuations in connectivity patterns, revealing how interactions between brain regions evolve over time during rest (Calhoun et al., 2014; Hutchison et al., 2013b). The utility of this approach has been demonstrated in various domains, including the prediction of behaviour (Chen, Nomi, Uddin, Duan, & Chen, 2017) and the identification of atypical connectivity states in depression (Kaiser, Whitfield-Gabrieli, Dillon, Goer, Beltzer, Minkel, Smoski, Dichter, & Pizzagalli, 2016) and schizophrenia (Rabany et al., 2019). In autism, recent studies have also reported alterations in the variability and transition between connectivity states, correlating with individual differences in autistic trait expression, particularly in the salience and default mode networks (Li, Zhu, Nguchu, Wang, Wang, Qiu, & Wang, 2020). Thus, dFC provides a useful framework for identifying and studying both local and global brain network dynamics in autism.

In the present study, we focus on the dynamic resting-state FC between the Left IPS – raTPJ, as a neural marker of the interaction between proactive distractor suppression and reactive attentional reorienting processes in autistic and neurotypical adults. For this purpose, we used three resting-state fMRI datasets obtained from the Autism Brain Imaging Data Exchange (ABIDE) repository (http://fcon_1000.projects.nitrc.org/indi/abide/) (Di Martino et al., 2014; Di Martino et al., 2017). Using a sliding-window approach (Kaiser, Whitfield-Gabrieli, Dillon, Goer, Beltzer, Minkel, Smoski, Dichter, & Pizzagalli, 2016), we characterized the temporal dynamics of functional connectivity between these regions by examining the occurrence of and transitions between states ranging from highly negative to highly positive correlation. We treat the connectivity between these nodes as reflective of efficient switching between internally maintained goals and externally triggered responses. Since atypicality in attentional flexibility and context updating are well documented in autism (Keehn et al., 2013; Geurts et al., 2009), we expected autistic participants to show a reduced likelihood of entering a high-negative correlation state of the Left IPS – raTPJ, potentially reflecting reduced functional segregation between these control modes. Instead, autistic individuals were expected to have a higher probability of entering a high-positive correlation state, potentially reflecting a greater tendency towards functional coupling between these regions. Furthermore, consistent with a dimensional conceptualisation of autism (Yao, Hu, Xie, Zheng, Liu, Chen, & Zheng, 2016; Abu-Akel et al., 2019; Li, Zhu, Nguchu, Wang, Wang, Qiu, & Wang, 2020), we hypothesised that a greater likelihood of transitioning into positive connectivity states would predict greater autistic trait expression at the individual level.

## METHODS

### Participants

Original fMRI and phenotypic data were obtained from the open-access Autism Brain Imaging Data Exchange (ABIDE) repository (http://fcon_1000.projects.nitrc.org/indi/abide/) (Di Martino et al., 2014; Di Martino et al., 2017). The study was conducted by combining two datasets from the Barrow Neurological Institute (comprising of resting-state fMRI data of 29 high-functioning autistic males and 29 typically developing (TD) matched controls) and the University of Leuven Sample 1 (comprising of the resting-state fMRI data of 14 high-functioning autistic males and 15 TD matched controls). To explore the findings in a larger cohort, a third dataset from Indiana University (comprising the resting-state fMRI data of 20 high-functioning autistic males and 20 TD matched controls) was incorporated. Participants included in the study were adults aged 18 and above. A key consideration in selection of the datasets was the fMRI scanning parameters, especially the repetition time (TR) - as a shorter TR enables better detection of rapidly changing trends in functional connectivity by improving temporal resolution.

### Clinical Assessment

Across all three datasets, autistic trait expression was assessed using the self-report Social Responsiveness Scale (SRS) (Constantino & Gruber, 2005). The SRS evaluates social challenges associated with autism and quantifies their levels of expression. The scale encompasses a total score and five subscales that assess social awareness, social cognition, social communication, social motivation, and autistic mannerisms. Higher SRS scores indicate a greater expression of autistic traits. Data demographics and clinical characteristics are available in Table 1.

**Table 1.** Demographic characteristics and autistic trait expression (all three datasets).

|  | **Barrow** |  |  | **Leuven** |  |  | **Indiana** |  |  |
|  | **ASD(n=29)<br>mean± SD** | **TD(n=29)<br>mean± SD** | **p-Value** | **ASD(n=14)<br>mean± SD** | **TD(n=15)<br>mean± SD** | **p-Value** | **ASD(n=20)<br>mean± SD** | **TD(n=20)<br>mean± SD** | **p-Value** |
|---|---|---|---|---|---|---|---|---|---|
| Age (years) | 37.4 ± 16.1 | 39.6 ± 15.1 | 0.604 | 21.7 ± 4.0 | 23.3 ± 2.9 | 0.223 | 25 ± 9.3 | 23.75 ± 4.89 | 0.3 |
| Sex | All males | All males |  | All males | All males |  | All males | All males |  |
| FIQ | 107.8 ± 13.7 | 112.4 ± 12.1 | 0.175 | 107.9 ± 13.9 | 114.8 ± 12.8 | 0.160 | 116.3 ± 11.8 | 117 ± 10.7 | 0.423 |
| SRS-Total(self-report) | 106.3 ± 30.4 | 27.9 ± 17.9 | <0.001 | 76.9 ± 24.2 | 43.6 ± 21.7 | <0.001 | 97.8 ± 34.5 | 44.9 ± 16.64 | <0.001 |
| SRS subscales |  |  |  |  |  |  |  |  |  |
| Social awareness | 11.4 ± 4.5 | 5.2 ± 2.8 | <0.001 | 9.2 ± 3.1 | 6.8 ± 2.8 | 0.03 | 12 ± 4.27 | 4.64 ± 2.46 | <0.001 |
| Social cognition | 19.7 ± 6.3 | 4.7 ± 4.3 | <0.001 | 14.5 ± 4.8 | 7.2 ± 4.8 | <0.001 | 17.07 ± 6.94 | 8.18 ± 3.92 | <0.001 |
| Social communication | 35.8 ± 10.9 | 7.6 ± 6.6 | <0.001 | 25 ± 6.9 | 14.4 ± 8.1 | <0.001 | 31.13 ± 12.04 | 14.73 ± 6.98 | <0.001 |
| Social motivation | 18.9 ± 6.3 | 6.4 ± 4.8 | <0.001 | 15 ± 4.8 | 7.9 ± 4.8 | <0.001 | 18 ± 6.93 | 10.45 ± 4.54 | 0.001 |
| Autistic mannerisms | 20.3 ± 6.8 | 4.1 ± 3.6 | <0.001 | 13.1 ± 5.1 | 7.1 ± 4.5 | 0.002 | 19.6 ± 8.08 | 6.9 ± 3.27 | <0.001 |

### Data acquisition

Data acquisition parameters for all the datasets are available in Supplementary material and were obtained from https://fcon_1000.projects.nitrc.org/indi/abide/: ABIDE II Barrow Neurological Institute, ABIDE I University of Leuven Sample 1, and ABIDE II Indiana University repositories, respectively.

### Data preprocessing and Denoising

Functional data was analysed in the CONN toolbox 19.c (https://www.nitrc.org/projects/conn/) (Whitfield-Gabrieli & Nieto-Castanon, 2012), an open-source software based on Statistical Parametric Mapping (SPM12, https://www.fil.ion.ucl.ac.uk/spm/) and MATLAB (MathWorks, Natick, MA). Data preprocessing and denoising were performed following the CONN default pipelines (Nieto-Castanon, 2020) with minimal adjustments. Full details of the preprocessing and denoising steps are available in the Supplementary Material.

### Dynamic FC analysis (sliding-window approach)

Two regions of interest (ROI) masks were obtained for the Left intraparietal sulcus (Left IPS) from Stanford’s FIND Lab repository of ROI masks (https://fcon_1000.projects.nitrc.org/indi/retro/find_stanford.html) and the right anterior temporoparietal junction (raTPJ) from Mars et al (Mars et al., 2012) (see Figure 1). An ROI-to-ROI sliding window dynamic FC analysis (Allen, Damaraju, Plis, Erhardt, Eichele, & Calhoun, 2014; Hutchison et al., 2013b) was conducted between the Left IPS – raTPJ, across all three datasets.

**Figure 1.**
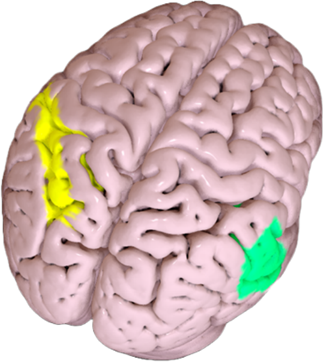
The Left IPS (yellow) and raTPJ (green) seed ROIs superimposed on the MNI brain surface in Surf Ice viewer. Centre of gravity (in MNI space) for the Left IPS: x = -35.78 , y = -46.33 , z = 46.93 and for the raTPJ: x = 57.72, y = -37.79, z = 20.67.

ROI-to-ROI dynamic FC analyses return connectivity matrices representing the temporal variability in dynamic FC between pairs of seeds. For the Barrow Neurological Institute dataset, a window length of 13TRs (39s) with a sliding window step of 1 TR (3s) was chosen, to ensure smooth transitions between windows, producing 108 temporal windows in total (120 volumes – 13 TRs +1). For the University of Leuven dataset, the window length was set to 22 TRs (37.4s) with a sliding window step of 2 TRs (3.4s), producing 115 temporal windows in total. Additionally, for the Indiana University dataset, the window length was set to 47 TRs (37.6s) with a sliding window step of 4 TRs (3.2s), producing 97 temporal windows. These parameters were selected to balance the sensitivity and specificity of the windows, ensuring the window was short enough to capture rapidly shifting FC dynamics yet long enough to minimize random fluctuations (Leonardi & Van De Ville, 2015; Preti, Bolton, & Van De Ville, 2017). They were also chosen in consideration for the differences in the scanning parameters across the three datasets, enabling consistency and comparability in the dynamic FC analysis.

The FC values (Fisher’s z-transformed correlation coefficient; z-scores) between the pair of ROIs were then computed for each sliding window and each subject in all three datasets. This yielded a set of beta-maps per subject that were later introduced into a general linear model for ROI-to-ROI group-level analysis. The effects were considered significant if p_uncorrected_<0.01 (two-sided) and p-FDR (False Discovery Rate) _corrected_ <0.05.

Thereafter, to identify the states of connectivity, each subject’s ROI-to-ROI connectivity values from each temporal window were classified into three states: negatively correlated state (z-scores < -0.50), uncorrelated state (−0.25 ≤ z-scores ≤ 0.25), and positively correlated state (z-scores > 0.5). It is worth noting that these classification thresholds are arbitrary and do not represent a categorical biological mechanism, but rather serve as analytical approaches to identify variable connectivity patterns. Moreover, based on our previous results with similar datasets (Bravo-Balsa et al., 2024) we have focused on these 3 states and ignored the intermediate states (in the 0.25 to 0.5 range) which are harder to interpret, and which essentially serve as transition between the other three states. In order to quantify the connectivity states, we extracted three indices, including the proportion of windows that fell into each connectivity state (Proportion); the average number of consecutive windows attributed to the same state (Mean Dwell Time – MDT) (Allen, Damaraju, Plis, Erhardt, Eichele, & Calhoun, 2014); and the probability of transitioning to a specific connectivity state (Probability of Transition – PT; Mo, Liang, Bardikoff, & Sabbagh, 2019). All these indices were computed using scripts written in Python (https://www.python.org/).

### Static FC analysis

We also assessed Static FC to determine whether insights from static and dynamic FC offer overlapping or complementary information. At the first-level analysis, the correlation coefficients between the ROIs were obtained for each subject. The resulting static beta maps were then introduced into a general linear model for group-level analysis. As with the dynamic FC analyses, results were considered significant at an uncorrected threshold of *p* < 0.01 and a false discovery rate (FDR)-corrected threshold of *p* < 0.05.

### Statistical Analyses

A two-sample t-test was conducted to compare the demographic characteristics and autistic traits among the autistic and TD groups. We then merged the Barrow Neurological Institute and the University of Leuven datasets for the next analysis steps. Pearson’s correlation analysis was then performed between the SRS scores and connectivity state indices (i.e., Proportion, MDT, and PT) to measure the relationship between these connectivity state indices and the extent of autistic trait expression among these combined datasets. Thereafter, these datasets were concatenated with the Indiana University dataset to investigate the findings in a larger cohort, followed by Pearson’s correlation analysis for all three datasets combined.

To evaluate the predictive power of connectivity states between the Left IPS – raTPJ for autistic trait expression, we conducted regression analyses first on the combination of two datasets (Barrow Neurological Institute and University of Leuven) and then on all three datasets combined. In these analyses, the connectivity index, group, and their interaction served as predictor variables, whereas the SRS score was the outcome variable. The primary focus of this step was to determine whether the connectivity metric or its interaction with the group significantly predicts the SRS scores and, hence, the expression of autistic traits.

## RESULTS

### Participant Characteristics

The data demographics and autistic trait expression measured with the SRS for all the three datasets have been summarized in Table 1. Across the datasets, two-sample t-tests reported no differences between the Autistic and TD groups in age (all ts < -0.95) or Full-Scale IQ (FIQ) (all ts < -1.56). However, the ASD group showed significantly higher scores on the SRS Total and all its subscales (all ts > 6.74; all p_s_ <0.05; Cohen’s d range = 2.05 - 3.23).

### Group Differences in dynamic FC

An Independent samples t-test was first performed on the combined Barrow and Leuven datasets, to investigate group differences between the autistic and TD groups, across all connectivity metrics for the three connectivity states (negatively correlated, uncorrelated, and positively correlated) of the Left IPS and raTPJ. The test revealed no significant differences between the groups across any connectivity index (max *t-value* = 1.65; min *p-value* = 0.102). When repeating the analysis across the three datasets (Barrow, Leuven, and Indiana) still no significant differences were discerned between the groups across any connectivity index (max *t-value* = 1.19; min *p-value* = 0.234). The detailed t-test results over all the connectivity states are included in the Supplementary material (Table S1 and Figure S1, S2).

### Static Functional Connectivity

We conducted static FC analysis to examine whether results from static FC overlap or complement dynamic FC outcomes. We observed no significant differences in the static FC between the ASD and TD groups for both the combined Barrow and Leuven samples (t = -0.01, p = 0.989), and the combined Barrow, Leuven, and Indiana samples (t = 0.88, p = 0.380).

### Association between autistic traits and connectivity patterns of Left IPS – raTPJ

First, we examined Pearson’s correlations between the various dynamic connectivity metrics and SRS total scores in both the combined Barrow and Leuven datasets and in the larger sample, including the Indiana dataset. Results showed that SRS was significantly positively correlated with dwell time in the positively correlated state in both the combined Barrow and Leuven sample (r = 0.23, p = 0.038) as well as the combined Barrow, Leuven, and Indiana sample (r = 0.19, p = 0.043) (see Figure S3). Other connectivity metrics did not show significant associations with SRS scores. Next, in both samples, we performed a series of regression analyses in which the connectivity metric, group, and their interaction were entered as predictors, and the SRS total score as the outcome measure. While the overall models were expected to be significant due to group effects on SRS total score, our primary aim was to identify whether specific connectivity metrics — or their interaction with groups — explained additional variance in autistic traits. Below we report only the statistically significant models, the full detailed results for all models are included in the Supplementary Material (Figures S4-S21).

### Regression results for the combined Barrow and Leuven datasets

We observed significant connectivity metrics predictors in three models (see Figure 2). First, in a model explaining 68% of the variance (Likelihood χ^2^ratio = 95.42, df = 6, p < 0.001, Pseudo R^2^ = 0.68), we observed a significant interaction between group and the proportion of positively correlated state (β = 56.60, SE = 28.71, Wald χ^2^ = 3.28, p = 0.049) such that higher proportions of positively correlated states were associated with increased SRS scores in the autistic participants (see Figure 2a). Second, in a model explaining 68% of the variance (Likelihood χ^2^ ratio = 95.94, df = 6, p < 0.001, Pseudo R^2^ = 0.68), we also observed a significant interaction between group and probability of transition to the uncorrelated state (β = -235.28, SE = 110.95, Wald χ^2^ = 4.50, p = 0.034), such that higher probability of transition to the uncorrelated state was associated with reduced SRS scores in the autistic participants (see Figure 2b). Third, in a model explaining 70% of the variance (Likelihood χ^2^ ratio = 100.73, p < 0.001, df = 6, Pseudo R^2^ = 0.70), we observed a significant interaction between group and probability of transitioning to the positively correlated state (β = 178.90, SE = 66.61, Wald χ^2^ = 7.21, p = 0.007) such that higher probability of transition to the positively correlated state was associated with increased SRS scores in the autistic participants (see Figure 2c). Notably, the positive association between SRS scores and the probability of transition to the positively correlated state was reversed for transitions to the uncorrelated state, with greater uncorrelated transitions predicting lower SRS scores. Details of all regression models are provided in supplementary material Figures S4-S12.

**Figure 2.**
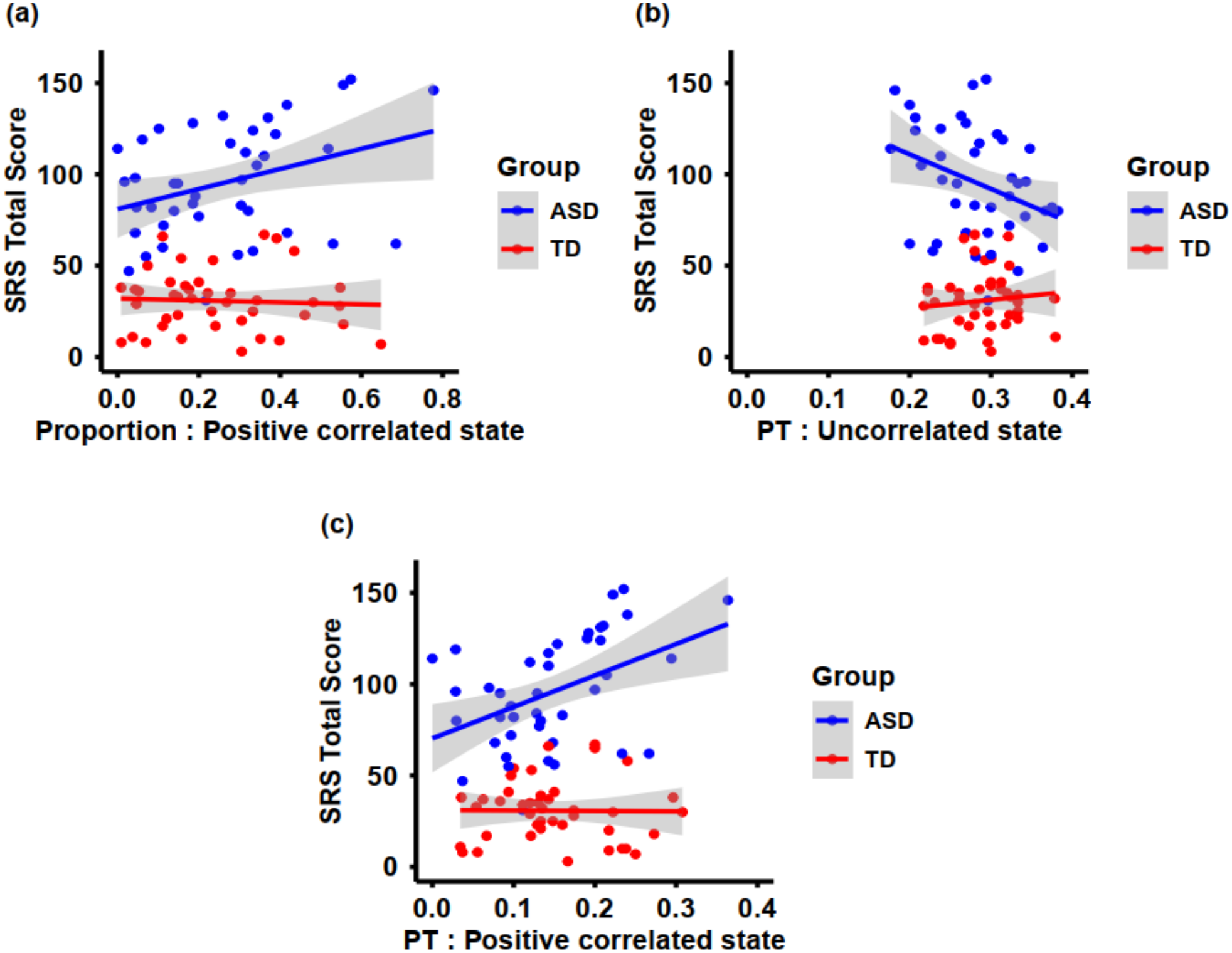
Association between connectivity metrics and autistic trait expression in both positive and uncorrelated states in ASD and TD groups of the combined Barrow and Leuven datasets. Autistic trait expression is quantified with the total score of the Social Responsiveness Scale (SRS). a) The association of the proportion of windows with SRS total scores in the positively correlated state; b) The association of the probability of transition (PT) with SRS total scores in the uncorrelated state; c) The association of PT with SRS total scores in the positively correlated state. All regression lines are depicted with the corresponding 95% Confidence Intervals.

### Regression results for the combined Barrow, Leuven, and Indiana datasets

Analysis of the three datasets combined maintained all the significant interactions reported for the two datasets (see figure 3). First, in a significant model explaining 65% of the variance (Likelihood χ^2^ratio = 113.96, df = 7, p < 0.001, Pseudo R^2^ = 0.65), we observed a significant interaction between group and the proportion of positively correlated state (β = 64.18, SE = 27.00, Wald χ^2^ = 5.65, p = 0.017) such that higher proportions of positively correlated states were associated with increased SRS scores in the autistic participants (see Figure 3a). Second, in a model explaining 65% of the variance (Likelihood χ^2^ratio = 114.95, df = 7, p < 0.001, Pseudo R^2^ = 0.65), we observed a significant interaction between group and probability of transitioning to the uncorrelated state (β = -249.71, SE = 97.31, Wald χ^2^ = 6.58, p = 0.010) such that higher probability of transition to the uncorrelated state was associated with reduced SRS scores in autistic participants (see Figure 3b). Third, in a model explaining 67% of the variance (Likelihood χ^2^ratio = 121.05, df = 7, p < 0.001, Pseudo R^2^ = 0.67), we observed a significant interaction between group and probability of transitioning to the positively correlated state (β = 201.53, SE = 61.32, Wald χ^2^ = 10.80, p = 0.001) such that higher probability of transition to the positively correlated state was associated with increased SRS scores in the autistic participants (see Figure 3c). As observed for the combined Barrow and Leuven datasets, the positive association between SRS scores and the probability of transitioning to the positively correlated state was reversed for transitions to the uncorrelated state, with greater uncorrelated transitions predicting lower SRS scores. Details of all regression models are provided in supplementary material Figures S13-S21.

**Figure 3.**
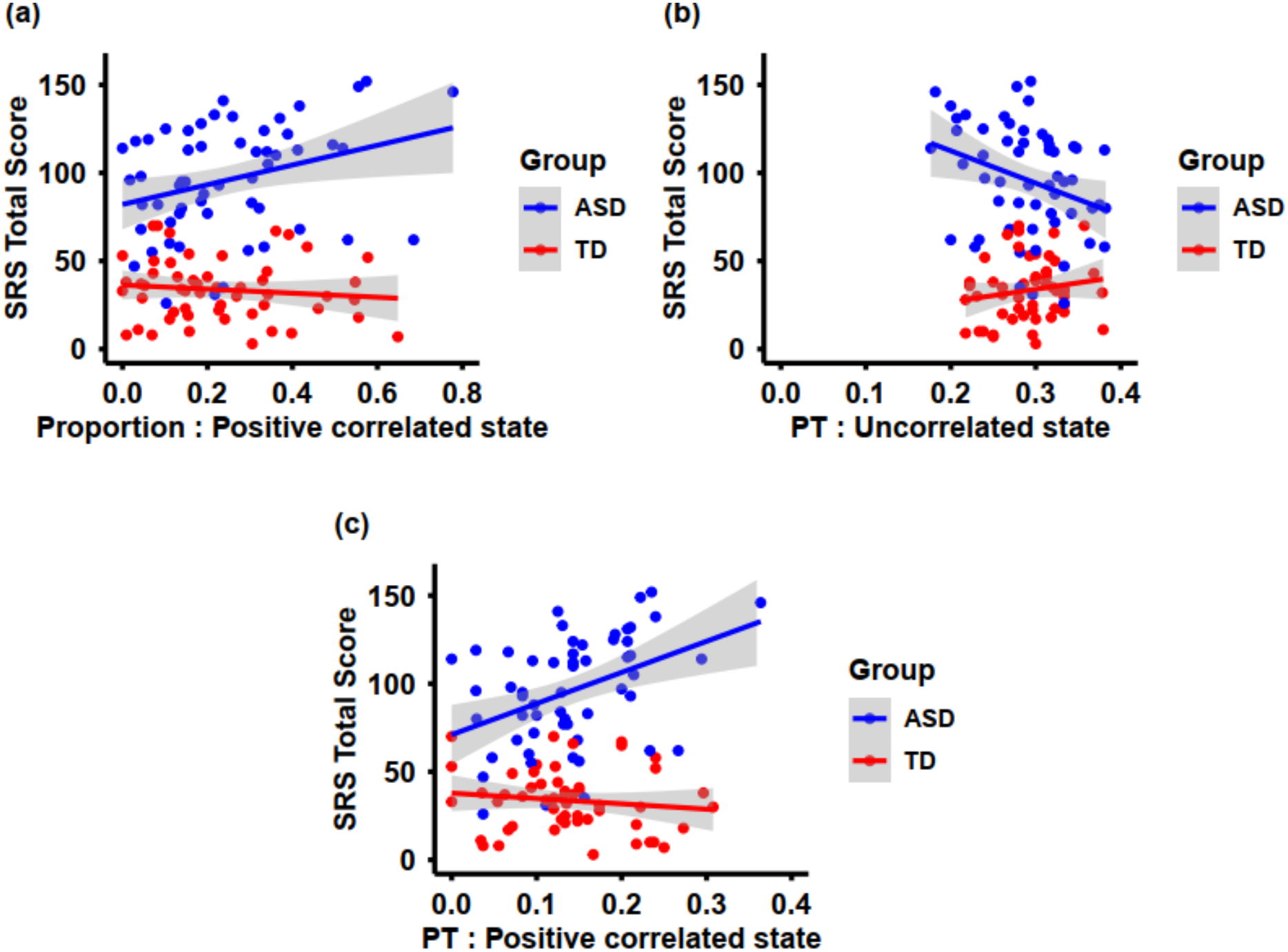
Association between connectivity metrics and autistic trait expression in both positive and uncorrelated states in ASD and TD groups of the combined Barrow, Leuven, and Indiana datasets. Autistic trait expression is quantified with the total score of the Social Responsiveness Scale (SRS). a) The association of the proportion of windows with SRS total scores in the positively correlated state; b) The association of the probability of transition (PT) with SRS total scores in the uncorrelated state; c) The association of PT with SRS total scores in the positive correlated state. All regression lines are depicted with the corresponding 95% Confidence Intervals.

## DISCUSSION

The present study examined the temporal coordination between two functionally distinct nodes of the attentional control network, implicated in proactive distractor suppression (left IPS) and reactive attentional reorienting (raTPJ). Although neither static nor dynamic FC differentiated autistic from neurotypical individuals, connectivity dynamics were associated with individual differences in autistic trait expression within the autistic group. Specifically, greater occupancy of and transition probability to highly positive connectivity states were associated with higher autistic trait expression, whereas more frequent transitions to the uncorrelated state were associated with lower trait expression. These complementary findings suggest that the temporal coordination of proactive and reactive attentional control mechanisms may be particularly relevant to phenotypic heterogeneity within autism.

The absence of group differences, alongside the associations with autistic trait expression, suggests that the temporal coordination of attentional control mechanisms may be more informative about phenotypic variability within autism than about diagnostic status. Given the established role of the left IPS in proactive distractor suppression (Mevorach et al., 2009; Mevorach et al., 2010) and the raTPJ in reactive attentional reorienting (Corbetta et al., 2008), a greater propensity towards positive coupling between these regions may reflect reduced flexibility in coordinating their respective control processes. Within the Dual Mechanisms of Control framework, which distinguishes sustained, anticipatory control from transient, stimulus-driven control (Braver, 2012; Gonthier et al., 2016), such coupling may reflect a tendency towards concurrent engagement or diminished temporal differentiation of these complementary mechanisms, potentially constraining their selective deployment in response to changing attentional demands.

The complementary finding that a lower probability of transitioning to the uncorrelated state was associated with greater autistic trait expression lends further support to this interpretation. Whereas positive coupling may reflect concurrent engagement of proactive and reactive control mechanisms, transitions to uncorrelated states may reflect periods of relative functional independence, allowing each mechanism to operate selectively. A reduced propensity for such decoupling may therefore constrain the flexible allocation of attentional control resources according to contextual demands, consistent with evidence of difficulties in context-appropriate cognitive control in autism (Mackie & Fan, 2016). Together, the greater propensity towards positive coupling and reduced transitions to uncorrelated states suggest that atypical attentional control in autism may arise, at least partly, from limitations in the dynamic coordination of otherwise distinct control mechanisms. Importantly, this pattern appears to characterize the extent of autistic trait expression rather than autism per se.

These findings can also be understood within the broader framework of functional network integration and segregation. Periods of weak or absent coupling may support specialized processing by allowing functionally distinct regions to operate relatively independently (Wig, 2017). Reduced transitions to uncorrelated states may thus reflect a diminished capacity for functional segregation, consistent with evidence of less differentiated functional network organization in autism (Rudie et al., 2012a). Optimal brain functioning, however, depends not on segregation or integration per se, but on the flexible reconfiguration of their balance (Lord et al., 2017). Evidence of altered transitions between connectivity states in autism (Watanabe & Rees, 2017) supports this perspective. Our findings extend this account to attentional control, suggesting that greater autistic trait expression may be associated with a reduced capacity to dynamically segregate neural systems supporting complementary control processes.

The association between highly positive connectivity states and greater autistic trait expression is consistent with previous reports of increased hyperconnected states in autism (Mash et al., 2019). Rather than reflecting enhanced functional integration, a greater propensity towards such states may signify reduced flexibility in network reconfiguration in response to changing cognitive demands. Such rigidity in neural dynamics has been implicated in restricted and repetitive behaviors, a core feature of the autistic phenotype (Supekar et al., 2021; Watanabe & Yamasue, 2025). In this context, the reduced probability of transitioning to uncorrelated states may reflect a complementary manifestation of network inflexibility, whereby functional coupling between distinct attentional control mechanisms is less readily modulated.

Our findings may also be interpreted within predictive coding accounts of autism, which emphasize atypical updating of internal representations in response to incoming sensory information (Van de Cruys et al., 2014; Zimmer et al., 2025). Greater positive coupling between the left IPS and raTPJ, alongside reduced transitions to uncorrelated states, may reflect constraints on the flexible coordination of top-down expectations and bottom-up signals. In social contexts, such constraints could compromise the ability to disengage from established expectations and reorient towards behaviourally relevant social cues, thereby affecting adaptive social orienting and mental state inference. This interpretation resonates with recent evidence linking the connectivity dynamics of attentional and mentalizing systems to autistic trait expression (Bravo Balsa et al., 2024).

### LIMITATIONS

Several limitations should be considered while interpreting the findings of this study. First, using multiple publicly available datasets from the ABIDE repository may have introduced some degree of heterogeneity in the MRI acquisition parameters and scanning protocols across the three datasets. Although the inclusion of an additional dataset allowed us to confirm the consistency of our results in a larger sample, variable acquisition parameters could have introduced some confounds, despite the absence of a statistically significant main effect of the dataset in our analyses. Second, the exclusive inclusion of male participants precludes examination of sex-related differences and limits generalisability to the broader autistic population. Third, although our hypothesis-driven selection of the left IPS and raTPJ enabled a targeted examination of attentional control dynamics, future studies should establish whether these connectivity patterns extend to broader functional networks. Fourth, given the number of connectivity metrics examined and the modest statistical evidence for some associations, the findings should be interpreted cautiously. While the consistency of the observed pattern following sample expansion lends support to its robustness, the overlapping samples do not constitute independent replication. Confirmation in independent cohorts is therefore warranted. Fifth, the neurocognitive significance of time-varying connectivity remains incompletely understood (Chen et al., 2017), and the limited theoretical guidance for selecting sliding-window parameters constrains cross-study comparability. Finally, while the SRS is widely used to measure autistic traits, its specific emphasis on social functioning may not fully capture the broader range of attentional differences that could contribute to individual variability in dynamic functional connectivity. Therefore, incorporating a more comprehensive assessment of attentional control and related cognitive functions might provide a better insight into the relationship between dynamic network organization and behavioural traits in autism. Finally, resting-state connectivity cannot establish whether the observed dynamics translate into difficulties coordinating proactive and reactive control during task performance and the SRS does not directly assess attentional control. Integrating behavioural measures with resting-state and task-based connectivity analyses would help establish the functional significance of these neural dynamics and clarify their contribution to phenotypic heterogeneity in autism.

## CONCLUSION

The current findings suggest that atypical attentional control in autism may reflect alterations in the temporal coordination between neural systems supporting proactive distractor suppression and reactive attentional reorienting. Within the autistic group, greater occupancy of and transition probability to positive connectivity states were associated with higher autistic trait expression, whereas transitions to uncorrelated states showed the opposite association. This complementary pattern, which remained consistent following sample expansion, suggests that greater autistic trait expression may be associated with reduced flexibility in modulating the functional coupling between these distinct control mechanisms. Importantly, the absence of group differences suggests that these connectivity dynamics may be more informative about phenotypic heterogeneity within autism than diagnostic status. By shifting the emphasis from the functioning of individual control mechanisms to their dynamic interplay, the present study offers a network-level perspective on attentional atypicalities in autism and provides a foundation for more integrative models of cognitive control in neurodevelopmental conditions.

## LIST OF ABBREVIATIONS

IPS: Intra-parietal Sulcus
raTPJ: right anterior Temporoparietal Junction
FC: Functional Connectivity
dFC: Dynamic Functional Connectivity
fMRI: functional Magnetic Resonance Imaging
ABIDE: Autism Brain Imaging Data Exchange
SRS: Social Responsiveness Scale
ASD: Autism Spectrum Disorder
TD: Typically Developing
DMC: Dual Mechanisms of Control
AQ: Autism Spectrum Quotient
TMS: Transcranial Magnetic Stimulation
TR: Repetition Time
ROI: Regions of Interest
MDT: Mean Dwell Time
PT: Probability of Transitioning
FIQ: Full-Scale IQ
df: Degrees of Freedom
SE: Standard Error
fNIRS: Functional Near-Infrared Spectroscopy

## Ethics approval and consent to participate

ABIDE I and II: All contributions were based on studies approved by the local Institutional Review Boards. In accordance with the Health Insurance Portability and Accountability (HIPAA) guidelines, both datasets were deidentified (no protected health information included and defaced structural images). Further ethical information available at http://fcon_1000.projects.nitrc.org/indi/abide/.

## Consent for publication

Consent for publication of anonymized data was obtained from all participants.

## Availability of data and materials

The data that support the findings of this study are openly available in ABIDE at https://fcon_1000.projects.nitrc.org/indi/abide/.

## Authors’ contributions

RP, AA and CM conceived and designed the study. RP collated and analyzed the data. RP, AA and CM interpreted the results. RP drafted the manuscript. All authors reviewed, edited, and approved the final version of the manuscript.

## Acknowledgements

Resting-state fMRI and phenotypic data were obtained from the open-access Autism Brain Imaging Data Exchange repository (ABIDE; http://fcon_1000.projects.nitrc.org/indi/abide/) (Di Martino et al., 2014; Martino et al., 2017). Data pre-processing and denoising were performed using batch scripts obtained from the CONN toolbox Handbook (Nieto-Castanon, 2020). A Python script to compute dynamic FC indices can be obtained from the first author.

## References

American Psychiatric Association (2013). Diagnostic and Statistical Manual of Mental Disorders. 5th edition.

Keehn, B., Müller, R.-A., & Townsend, J. (2013). Atypical attentional networks and the emergence of autism. Neuroscience & Biobehavioral Reviews, 37(2), 164–183. 10.1016/j.neubiorev.2012.11.014

Dawson, G., Toth, K., Abbott, R., Osterling, J., Munson, J., Estes, A., & Liaw, J. (2004). Early social attention impairments in autism: social orienting, joint attention, and attention to distress. Developmental psychology, 40(2), 271–283. 10.1037/0012-1649.40.2.271

Pelphrey, K. A., Sasson, N. J., Reznick, J. S., Paul, G., Goldman, B. D., & Piven, J. (2002). Visual scanning of faces in autism. Journal of autism and developmental disorders, 32(4), 249–261. 10.1023/a:1016374617369

Chen, F. S., & Yoon, J. M. D. (2011). Brief report: Broader autism phenotype predicts spontaneous reciprocity of direct gaze. Journal of Autism and Developmental Disorders, 41(8), 1131–1134. 10.1007/s10803-010-1136-2

Tully, L. M., Lincoln, S. H., & Hooker, C. I. (2014). Attentional control mediates the relationship between social anhedonia and social impairment. Frontiers in psychology, 5, 1384. 10.3389/fpsyg.2014.01384

Dichter, G. S., & Belger, A. (2007). Social stimuli interfere with cognitive control in autism. NeuroImage, 35(3), 1219–1230. 10.1016/j.neuroimage.2006.12.038

Braver, T. S., Gray, J. R., & Burgess, G. C. (2007). Explaining the many varieties of working memory variation: Dual mechanisms of cognitive control. In A. R. A. Conway, C. Jarrold, M. J. Kane (Eds.) & A. Miyake & J. N. Towse (Ed.), Variation in working memory (pp. 76–106). Oxford University Press.

Braver, T. S., Paxton, J. L., Locke, H. S., & Barch, D. M. (2009). Flexible neural mechanisms of cognitive control within human prefrontal cortex. Proceedings of the National Academy of Sciences of the United States of America, 106(18), 7351–7356. 10.1073/pnas.0808187106

Braver T. S. (2012). The variable nature of cognitive control: a dual mechanisms framework. Trends in cognitive sciences, 16(2), 106–113. 10.1016/j.tics.2011.12.010

Keehn, B., Nair, A., Lincoln, A. J., Townsend, J., & Müller, R.-A. (2013). Under-reactive but easily distracted: An fMRI investigation of attentional capture in autism spectrum disorder. Developmental Cognitive Neuroscience, 4, 64–76. 10.1016/j.dcn.2012.11.005

Landry, O., & Parker, A. (2013). A meta-analysis of visual orienting in autism. Frontiers in human neuroscience, 7, 833. 10.3389/fnhum.2013.00833

Landry, R., & Bryson, S. E. (2004). Impaired disengagement of attention in young children with autism. Journal of child psychology and psychiatry, and allied disciplines, 45(6), 1115–1122. 10.1111/j.1469-7610.2004.00304.x

Zwaigenbaum, L., Bryson, S., Rogers, T., Roberts, W., Brian, J., & Szatmari, P. (2005). Behavioral manifestations of autism in the first year of life. International journal of developmental neuroscience : the official journal of the International Society for Developmental Neuroscience, 23(2-3), 143–152. 10.1016/j.ijdevneu.2004.05.001

Muller Spaniol, M., Shalev, L., & Mevorach, C. (2018). Reduced distractor interference in neurotypical adults with high expression of autistic traits irrespective of stimulus type. Autism research : official journal of the International Society for Autism Research, 11(10), 1345–1355. 10.1002/aur.2005

Abu-Akel, A., Apperly, I., Spaniol, M.M. et al. Diametric effects of autism tendencies and psychosis proneness on attention control irrespective of task demands. Sci Rep 8, 8478 (2018). 10.1038/s41598-018-26821-7

O’Riordan, M., & Plaisted, K. (2001). Enhanced discrimination in autism. The Quarterly Journal of Experimental Psychology A: Human Experimental Psychology, 54A(4), 961–979. 10.1080/02724980042000543

Joseph, R.M., Keehn, B., Connolly, C., Wolfe, J.M. and Horowitz, T.S. (2009), Why is visual search superior in autism spectrum disorder?. Developmental Science, 12: 1083–1096. 10.1111/j.1467-7687.2009.00855.x

Kelly, S. E., Schmitt, L. M., Sweeney, J. A., & Mosconi, M. W. (2021). Reduced Proactive Control Processes Associated With Behavioral Response Inhibition Deficits in Autism Spectrum Disorder. Autism research : official journal of the International Society for Autism Research, 14(2), 389–399. 10.1002/aur.2415

Schmitt, L.M., White, S.P., Cook, E.H., Sweeney, J.A. and Mosconi, M.W. (2018), Cognitive mechanisms of inhibitory control deficits in autism spectrum disorder. J Child Psychol Psychiatr, 59: 586–595. 10.1111/jcpp.12837

Fischer, J., Koldewyn, K., Jiang, Y. V., & Kanwisher, N. (2014). Unimpaired Attentional Disengagement and Social Orienting in Children With Autism. Clinical Psychological Science, 2(2), 214–223. 10.1177/2167702613496242

Fischer, J., Smith, H., Martinez-Pedraza, F., Carter, A. S., Kanwisher, N., & Kaldy, Z. (2016). Unimpaired attentional disengagement in toddlers with autism spectrum disorder. Developmental science, 19(6), 1095–1103. 10.1111/desc.12386

Wilson, C. E., & Saldaña, D. (2019). No evidence of atypical attentional disengagement in autism: A study across the spectrum. Autism, 23(3), 677–688. 10.1177/1362361318768025

D’Cruz, A. M., Ragozzino, M. E., Mosconi, M. W., Shrestha, S., Cook, E. H., & Sweeney, J. A. (2013). Reduced behavioral flexibility in autism spectrum disorders. Neuropsychology, 27(2), 152–160. 10.1037/a0031721

Corbetta, M., Patel, G., & Shulman, G. L. (2008). The reorienting system of the human brain: From environment to theory of mind. Neuron, 58(3), 306–324. 10.1016/j.neuron.2008.04.017

Krall, S. C., Volz, L. J., Oberwelland, E., Grefkes, C., Fink, G. R., & Konrad, K. (2016). The right temporoparietal junction in attention and social interaction: A transcranial magnetic stimulation study. Human brain mapping, 37(2), 796–807. 10.1002/hbm.23068

Rogier B. Mars, Jérôme Sallet, Urs Schüffelgen, Saad Jbabdi, Ivan Toni, Matthew F. S. Rushworth, Connectivity-Based Subdivisions of the Human Right “Temporoparietal Junction Area”: Evidence for Different Areas Participating in Different Cortical Networks, Cerebral Cortex, Volume 22, Issue 8, August 2012, Pages 1894–1903, 10.1093/cercor/bhr268

Kubit, B., & Jack, A. I. (2013). Rethinking the role of the rTPJ in attention and social cognition in light of the opposing domains hypothesis: findings from an ALE-based meta-analysis and resting-state functional connectivity. Frontiers in human neuroscience, 7, 323. 10.3389/fnhum.2013.00323

Bzdok, D., Langner, R., Schilbach, L., Jakobs, O., Roski, C., Caspers, S., Laird, A. R., Fox, P. T., Zilles, K., & Eickhoff, S. B. (2013). Characterization of the temporo-parietal junction by combining data-driven parcellation, complementary connectivity analyses, and functional decoding. NeuroImage, 81, 381–392. 10.1016/j.neuroimage.2013.05.046

Krall, S. C., Rottschy, C., Oberwelland, E., Bzdok, D., Fox, P. T., Eickhoff, S. B., Fink, G. R., & Konrad, K. (2015). The role of the right temporoparietal junction in attention and social interaction as revealed by ALE meta-analysis. Brain structure & function, 220(2), 587–604. 10.1007/s00429-014-0803-z

Nummenmaa, L., Engell, A. D., von dem Hagen, E., Henson, R. N., & Calder, A. J. (2012). Autism spectrum traits predict the neural response to eye gaze in typical individuals. NeuroImage, 59(4), 3356–3363. 10.1016/j.neuroimage.2011.10.075

von dem Hagen, E. A., Nummenmaa, L., Yu, R., Engell, A. D., Ewbank, M. P., & Calder, A. J. (2011). Autism spectrum traits in the typical population predict structure and function in the posterior superior temporal sulcus. Cerebral cortex (New York, N.Y. : 1991), 21(3), 493–500. 10.1093/cercor/bhq062

Abu-Akel, A., Apperly, I. A., Wood, S. J., Hansen, P. C., & Mevorach, C. (2017). Autism tendencies and psychosis proneness interactively modulate saliency cost. Schizophrenia Bulletin, 43(1), 142–151. 10.1093/schbul/sbw066

Bravo Balsa, L., Abu-Akel, A., & Mevorach, C. (2024). Dynamic functional connectivity in the right temporoparietal junction captures variations in male autistic trait expression. Autism research : official journal of the International Society for Autism Research, 17(4), 702–715. 10.1002/aur.3117

Mevorach, C., Hodsoll, J., Allen, H., Shalev, L., & Humphreys, G. (2010). Ignoring the elephant in the room: a neural circuit to downregulate salience. The Journal of Neuroscience, 30(17), 6072–9. 10.1523/JNEUROSCI.0241-10.2010

Osada, T., Ohta, S., Ogawa, A., Tanaka, M., Suda, A., Kamagata, K., Hori, M., Aoki, S., Shimo, Y., Hattori, N., Shimizu, T., Enomoto, H., Hanajima, R., Ugawa, Y., & Konishi, S. (2019). An Essential Role of the Intraparietal Sulcus in Response Inhibition Predicted by Parcellation-Based Network. The Journal of neuroscience : the official journal of the Society for Neuroscience, 39(13), 2509–2521. 10.1523/JNEUROSCI.2244-18.2019

Mevorach, C., Shalev, L., Allen, H. A., & Humphreys, G. W. (2009). The left intraparietal sulcus modulates the selection of low salient stimuli. Journal of cognitive neuroscience, 21(2), 303–315. 10.1162/jocn.2009.21044

Allen, E. A., Damaraju, E., Plis, S. M., Erhardt, E. B., Eichele, T., & Calhoun, V. D. (2014). Tracking whole brain connectivity dynamics in the resting state. Cerebral Cortex, 24(3), 663–676. 10.1093/cercor/bhs352

Hutchison, R. M., Womelsdorf, T., Gati, J. S., Everling, S., & Menon, R. S. (2013). Resting-state networks show dynamic functional connectivity in awake humans and anesthetized macaques. Human brain mapping, 34(9), 2154–2177. 10.1002/hbm.22058

Calhoun, V. D., Miller, R., Pearlson, G., & Adalı, T. (2014). The chronnectome: time-varying connectivity networks as the next frontier in fMRI data discovery. Neuron, 84(2), 262–274. 10.1016/j.neuron.2014.10.015

Hutchison, R. M., Womelsdorf, T., Allen, E. A., Bandettini, P. A., Calhoun, V. D., Corbetta, M., Della Penna, S., Duyn, J. H., Glover, G. H., Gonzalez-Castillo, J., Handwerker, D. A., Keilholz, S., Kiviniemi, V., Leopold, D. A., de Pasquale, F., Sporns, O., Walter, M., & Chang, C. (2013). Dynamic functional connectivity: promise, issues, and interpretations. NeuroImage, 80, 360–378. 10.1016/j.neuroimage.2013.05.079

Chen, H., Nomi, J. S., Uddin, L. Q., Duan, X. J., & Chen, H. F. (2017). Intrinsic functional connectivity variance and state specific under-connectivity in autism. Human Brain Mapping, 38(11), 5740–5755. 10.1002/hbm.23764

Kaiser, R. H., Whitfield-Gabrieli, S., Dillon, D. G., Goer, F., Beltzer M., Minkel, J., Smoski, M., Dichter, and G., Pizzagalli, D. A. (2016). Dynamic resting-state functional connectivity in major depression. Neuropsychopharmacology, 41, 1822–1830. 10.1038/npp.2015.352

Rabany, L., Brocke, S., Calhoun, V. D., Pittman, B., Corbera, S., Wexler, B. E., Bell, M. D., Pelphrey, K., Pearlson, G. D., & Assaf, M. (2019). Dynamic functional connectivity in schizophrenia and autism spectrum disorder: Convergence, divergence and classification. NeuroImage. Clinical, 24, 101966. 10.1016/j.nicl.2019.101966

Li, Y., Zhu, Y., Nguchu, B. A., Wang, Y., Wang, H., Qiu, B., & Wang, X. (2020). Dynamic Functional Connectivity Reveals Abnormal Variability and Hyper-connected Pattern in Autism Spectrum Disorder. Autism research : official journal of the International Society for Autism Research, 13(2), 230–243. 10.1002/aur.2212

Di Martino, A., Yan, C.G., Li, Q., Denio, E., Castellanos, F.X., Alaerts, K., et al. (2014). The autism brain imaging data exchange: Towards a large-scale evaluation of the intrinsic brain architecture in autism. Molecular Psychiatry, 19, 659– 667. 10.1038/mp.2013.78

Di Martino, O’Connor, D., Chen, B., et al. (2017). Enhancing studies of the connectome in autism using the autism brain imaging data exchange II. Scientific Data, 4, 170010. 10.1038/sdata.2017.10

Geurts, H. M., Corbett, B., & Solomon, M. (2009). The paradox of cognitive flexibility in autism. Trends in cognitive sciences, 13(2), 74–82. 10.1016/j.tics.2008.11.006

Yao, Z. J., Hu, B., Xie, Y. W., Zheng, F., Liu, G. Y., Chen, X. J., & Zheng, W. H. (2016). Resting-state time-varying analysis reveals aberrant variations of functional connectivity in autism. Frontiers in Human Neuroscience, 10, 463. 10.3389/fnhum.2016.00463

Abu-Akel, A., Allison, C., Baron-Cohen, S., Heinke, D. (2019). The distribution of autistic traits across the autism spectrum: Evidence for discontinuous subpopulations underlying the autistic continuum. Molecular Autism, 10(24). 10.1186/s13229-019-0275-3

Constantino, J.N., Gruber, C.P. (2005). Social Responsiveness Scale. Los Angeles, CA: Western Psychological Services.

Whitfield-Gabrieli, S., & Nieto-Castanon, A. (2012). Conn: a functional connectivity toolbox for correlated and anticorrelated brain networks. Brain connectivity, 2(3), 125–141. 10.1089/brain.2012.0073

Nieto-Castanon, A. (2020). Handbook of functional connectivity Magnetic Resonance Imaging methods in CONN. Boston, MA: Hilbert Press. Retrieved from https://www.researchgate.net/publication/339460691_Handbook_of_functional_connectivity_Magnetic_Resonance_Imaging_methods_in_CONN.

Leonardi, N., & Van De Ville, D. (2015). On spurious and real fluctuations of dynamic functional connectivity during rest. NeuroImage, 104, 430–436. 10.1016/j.neuroimage.2014.09.007

Preti, M. G., Bolton, T. A., & Van De Ville, D. (2017). The dynamic functional connectome: State-of-the-art and perspectives. NeuroImage, 160, 41–54. 10.1016/j.neuroimage.2016.12.061

Shuliang Mo, Liang Liang, Nicole Bardikoff, Mark A. Sabbagh, Shifting visual attention to social and non-social stimuli in Autism Spectrum Disorders, Research in Autism Spectrum Disorders, Volume 65, 2019, Pages 56-64, ISSN 1750-9467, 10.1016/j.rasd.2019.05.006

Gonthier, C., Braver, T. S., & Bugg, J. M. (2016). Dissociating proactive and reactive control in the Stroop task. Memory & cognition, 44(5), 778–788. 10.3758/s13421-016-0591-1

Mackie, M. A., & Fan, J. (2016). Reduced Efficiency and Capacity of Cognitive Control in Autism Spectrum Disorder. Autism research : official journal of the International Society for Autism Research, 9(3), 403–414. 10.1002/aur.1517

Wig G. S. (2017). Segregated Systems of Human Brain Networks. Trends in cognitive sciences, 21(12), 981–996. 10.1016/j.tics.2017.09.006

Rudie, J. D., Brown, J. A., Beck-Pancer, D., Hernandez, L. M., Dennis, E. L., Thompson, P. M., Bookheimer, S. Y., & Dapretto, M. (2012). Altered functional and structural brain network organization in autism. NeuroImage. Clinical, 2, 79–94. 10.1016/j.nicl.2012.11.006

Lord, L. D., Stevner, A. B., Deco, G., & Kringelbach, M. L. (2017). Understanding principles of integration and segregation using whole-brain computational connectomics: implications for neuropsychiatric disorders. *Philosophical transactions. Series A*, Mathematical, physical, and engineering sciences, 375(2096), 20160283. 10.1098/rsta.2016.0283

Watanabe, T., & Rees, G. (2017). Brain network dynamics in high-functioning individuals with autism. Nature communications, 8, 16048. 10.1038/ncomms16048

Mash, L. E., Linke, A. C., Olson, L. A., Fishman, I., Liu, T. T., & Müller, R. A. (2019). Transient states of network connectivity are atypical in autism: A dynamic functional connectivity study. Human brain mapping, 40(8), 2377–2389. 10.1002/hbm.24529

Supekar, K., Ryali, S., Mistry, P. et al. Aberrant dynamics of cognitive control and motor circuits predict distinct restricted and repetitive behaviors in children with autism. Nat Commun 12, 3537 (2021). 10.1038/s41467-021-23822-5

Watanabe, T., & Yamasue, H. (2025). Noninvasive reduction of neural rigidity alters autistic behaviors in humans. Nature neuroscience, 28(6), 1348–1360. 10.1038/s41593-025-01961-y

Van de Cruys, S., Evers, K., Van der Hallen, R., Van Eylen, L., Boets, B., de-Wit, L., & Wagemans, J. (2014). Precise minds in uncertain worlds: predictive coding in autism. Psychological review, 121(4), 649–675. 10.1037/a0037665

Zimmer, L., Richardson, H., Pletti, C., Paulus, M., & Schuwerk, T. (2025). Predictive responses in the Theory of Mind network: A comparison of autistic and non-autistic adults. Cortex; a journal devoted to the study of the nervous system and behavior, 187, 159–171. 10.1016/j.cortex.2025.04.006

Chen, J. E., Rubinov, M., & Chang, C. (2017). Methods and Considerations for Dynamic Analysis of Functional MR Imaging Data. Neuroimaging clinics of North America, 27(4), 547–560. 10.1016/j.nic.2017.06.009

