## Supplementary Material for "Dynamic Functional Connectivity within the Cognitive Control Network in Autism Spectrum Disorder"

**Data acquisition parameters for Barrow Neurological Institute dataset (ABIDE II repository)**

Anatomical and functional MRI data was acquired using a 3 Tesla Phillips Ingenia scanner at the Barrow Neurological Institute. The session began with a resting-state functional MRI scan with eyes closed, acquired using an echo-planar imaging (EPI) sequence (TR = 3000ms, TE = 25ms, matrix size = 64x64, FOV = 240x240mm; flip angle = 80°; slice thickness = 4mm; number of slices = 50; slice scan order = ascend). The resting-state scan lasted 6 minutes, yielding a total of 120 volumes. Following the functional scan, high-resolution T1-weighted anatomical images were acquired (slice thickness = 1.2mm; repetition time (TR) = “shortest”; echo time (TE) = “shortest”; matrix size = 244x227; field of view (FOV) = 270x252mm; acquisition time = 5 min 34 s).

**Data acquisition parameters for University of Leuven Sample 1 dataset (ABIDE I repository)**

Anatomical and functional MRI scans were acquired using a 3 Tesla Phillips MRI scanner (Best, the Netherlands). The scanning session began with the acquisition of a high-resolution T1-weighted structural scan (slice thickness = 1.2mm; repetition time (TR) = 9.6ms; echo time (TE) = 4.6ms; matrix size = 256x256; field of view (FOV) = 250x250mm; acquisition time = 6 min 38 s). Following the anatomical scan, a resting-state functional MRI scan was performed, during which participants were instructed to fixate their eyes on a white cross presented against a black background. Functional images were obtained using an echo-planar imaging (EPI) sequence (TR = 1700ms, TE = 33ms; matrix size = 64x64, FOV = 230mm; flip angle 90°; slice thickness = 4mm; number of slices = 32; slice scan order = ascend). The resting state scan lasted 7 minutes and consisted of 250 volumes.

**Data acquisition parameters for Indiana University dataset (ABIDE II repository)**

Anatomical and functional MRI scans were acquired using a SIEMENS MAGNETOM TrioTim syngo MR B17 scanner. The scanning session involved the acquisition of a high-resolution structural scan (slice thickness = 0.7mm; repetition time (TR) = 2400ms; echo time (TE) = 2.3ms; matrix size = 320x320; field of view (FOV) = 224x224mm; acquisition time = 7 min 02 s). For the resting-state functional MRI scan, participants were instructed to lie still in the scanner with eyes open, while staying awake. Functional images were obtained using an echo-planar imaging (EPI) sequence (TR = 813ms, TE = 28ms; matrix size = 64x64, FOV = 220mm; flip angle 60°; slice thickness = 3.4mm; number of slices = 42; slice scan order = interleaved). The resting state scan lasted 16 minutes 21 seconds, however, the data from the first 6 minutes has been shared, consisting of 433 volumes.

**Data Preprocessing steps (all datasets)**

The functional scans underwent several preprocessing steps to prepare them for analysis. First, they were realigned to the first volume to correct for any head movement, followed by unwarping to remove the distortions caused by interactions between movement and magnetic field inhomogeneities. Then, slice-timing correction was applied using temporal interpolation to match the middle slice. Next, the functional images were co-registered with the structural scans and then, spatially normalised into standard Montreal Neurological Institute (MNI) space. This was followed by segmentation into white matter, grey matter, cerebrospinal fluid (CSF) and finally, spatial smoothing with an isotropic 8mm full-width-at-half-maximum (FWHM) Gaussian kernel (Alaerts et al. 2014).

**Data Denoising steps (all datasets)**

Motion correction was carried out using the Artifact Detection Tool (ART, www.nitrc.org/pro jects/artifact_detect/) to identify outlier scans for scrubbing. Additionally, further noise from physiological sources was removed using CompCor, a method that involves extracting principal components from signals in the white matter and cerebrospinal fluid (CSF) (Behzadi, Restom, Liau & Liu, 2007). These outlier scans, components from CompCor, and the six head motion parameters obtained from motion correction were all included as confounds in a first-level regression model. This was followed by linear detrending, despiking, and band-pass filtering (0.01-0.08 Hz) to remove slow drifts and high-frequency noise, related to cardiac and respiratory activity (Díez-Cirarda et al. 2018; Kaiser et al., 2016; Wylie, Tregellas, Bear and Legget, 2020).

*Table S1: Independent samples t-test results by group for each connectivity index across all connectivity states, for (1) Barrow + Leuven combined, and (2) Barrow + Leuven + Indiana combined datasets.*

|  | **Barrow + Leuven** | |  |  | **Barrow+ Leuven + Indiana** | | |  |
| --- | --- | --- | --- | --- | --- | --- | --- | --- |
|  | **ASD** | **TD** |  |  | **ASD** | **TD** |  |  |
|  | **Mean ± SD** | **Mean ± SD** | **t-Value** | **p-Value** | **Mean ± SD** | **Mean ± SD** | **t-Value** | **p-Value** |
| **Proportion**  **(Negatively correlated state)** | 0.15 ± 0.11 | 0.14 ± 0.11 | 0.621 | 0.536 | 0.17 ± 0.12 | 0.16 ± 0.12 | 0.118 | 0.906 |
| **Proportion**  **(Uncorrelated state)** | 0.29 ± 0.11 | 0.33 ± 0.11 | -1.652 | 0.102 | 0.30 ± 0.10 | 0.32 ± 0.10 | -1.196 | 0.234 |
| **Proportion**  **(Positively correlated state)** | 0.27 ± 0.19 | 0.24 ± 0.16 | 0.662 | 0.510 | 0.26 ± 0.18 | 0.23 ± 0.16 | 0.743 | 0.459 |
| **MDT**  **(Negatively correlated state)** | 5.68 ± 4.03 | 4.98 ± 2.92 | 0.914 | -0.363 | 5.78 ± 3.73 | 5.6 ± 3.32 | 0.308 | 0.759 |
| **MDT**  **(Uncorrelated state)** | 4.36 ± 1.57 | 4.45 ± 1.36 | -0.261 | 0.795 | 4.30 ± 1.47 | 4.3 ± 1.34 | 0.158 | 0.875 |
| **MDT**  **(Positively correlated state)** | 7.58 ± 5.10 | 6.3 ± 3.37 | 1.361 | 0.178 | 7.31 ± 4.7 | 6.54 ± 3.66 | 1.019 | 0.310 |
| **PT**  **(Negatively correlated state)** | 0.09 ± 0.04 | 0.09 ± 0.05 | 0.068 | 0.946 | 0.09 ± 0.05 | 0.10 ± 0.06 | -0.412 | 0.681 |
| **PT**  **(Uncorrelated state)** | 0.28 ± 0.05 | 0.28 ± 0.04 | -0.572 | 0.569 | 0.28 ± 0.05 | 0.29 ± 0.04 | -0.720 | 0.473 |
| **PT**  **(Positively correlated state)** | 0.15 ± 0.08 | 0.15 ± 0.07 | -0.039 | 0.969 | 0.14 ± 0.07 | 0.13 ± 0.07 | 0.558 | 0.578 |

A)
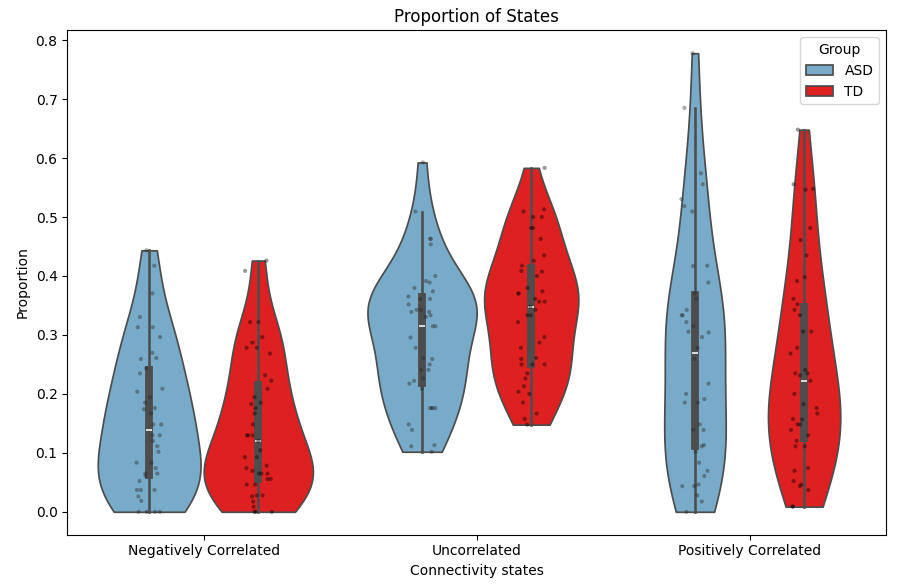

B)
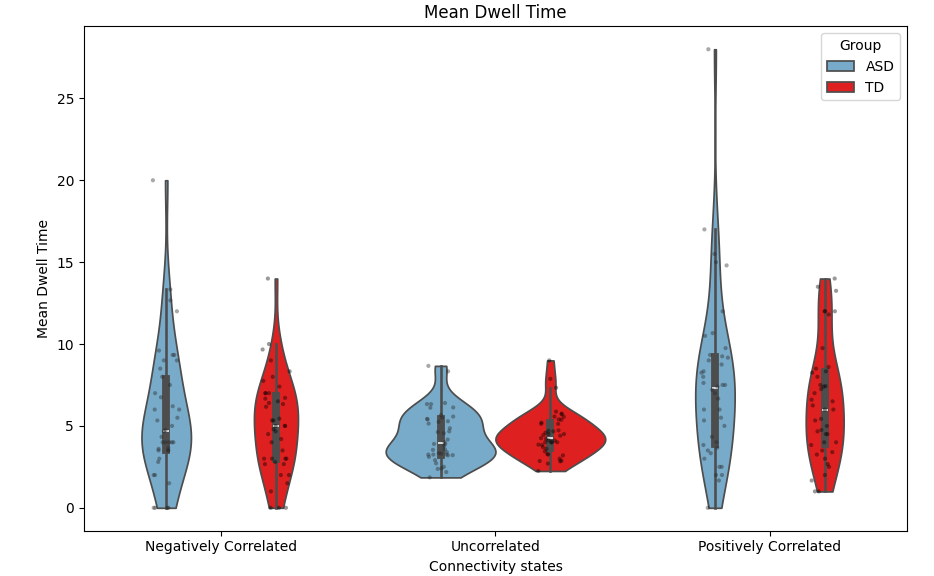

C)
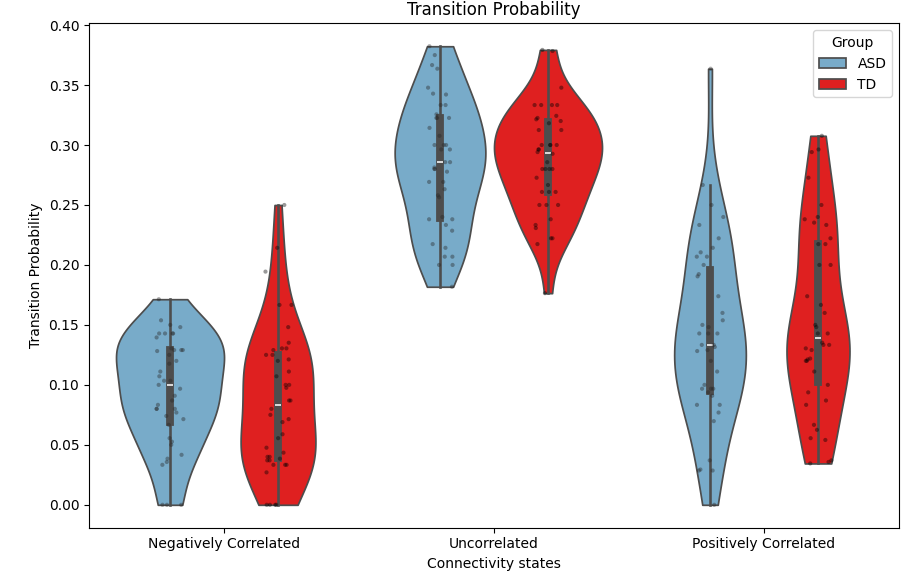

*Figure S1: T-test results for connectivity state indices by group for Barrow and Leuven datasets combined, for the Left IPS - raTPJ. A) Proportion of windows in each connectivity state, B) Mean Dwell Time in each connectivity state, and C) Probability of transition (all p-values > 0.05)*

A)
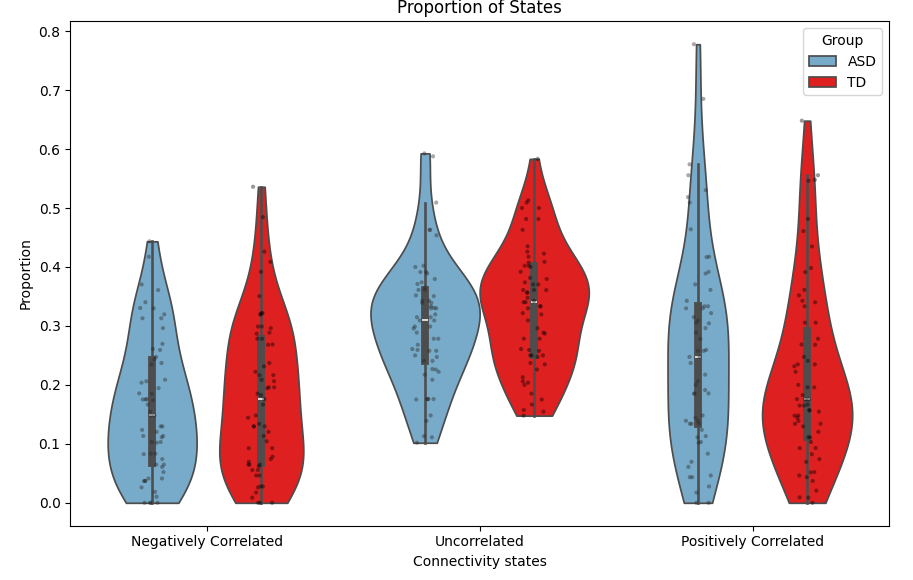

B)
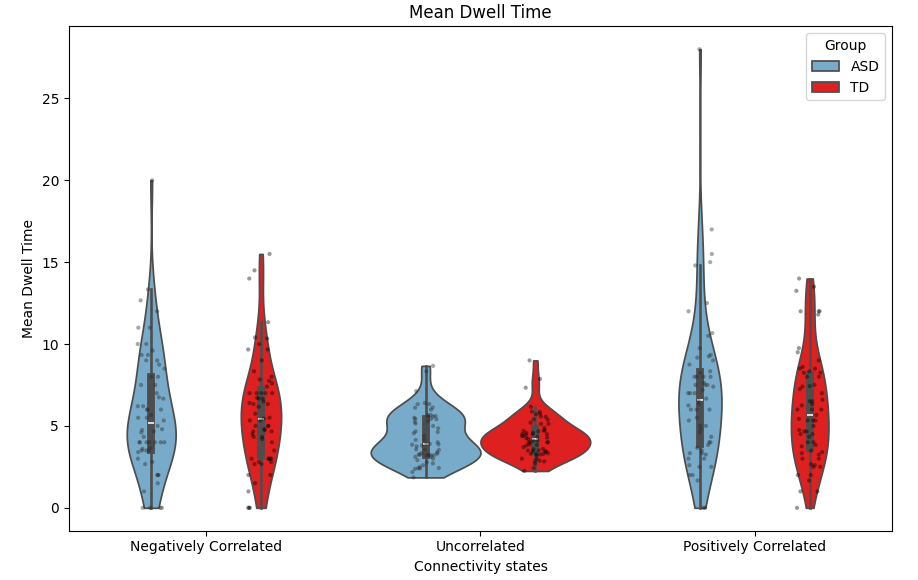

C)
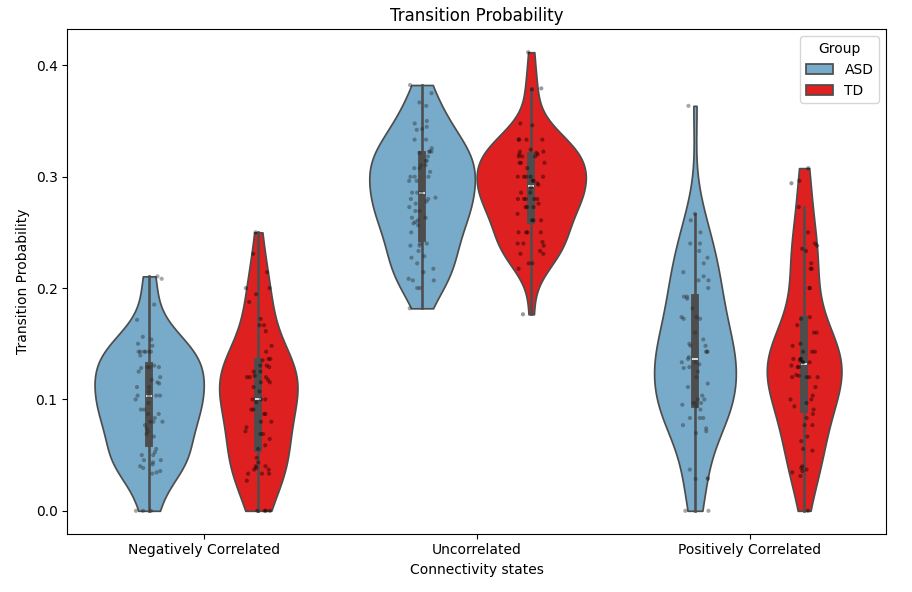

*Figure S2: T-test results for connectivity state indices by group for Barrow, Leuven, and Indiana datasets combined, for the Left IPS - raTPJ. A) Proportion of windows in each connectivity state, B) Mean Dwell Time in each connectivity state, and C) Probability of transition (all p-values > 0.05)*

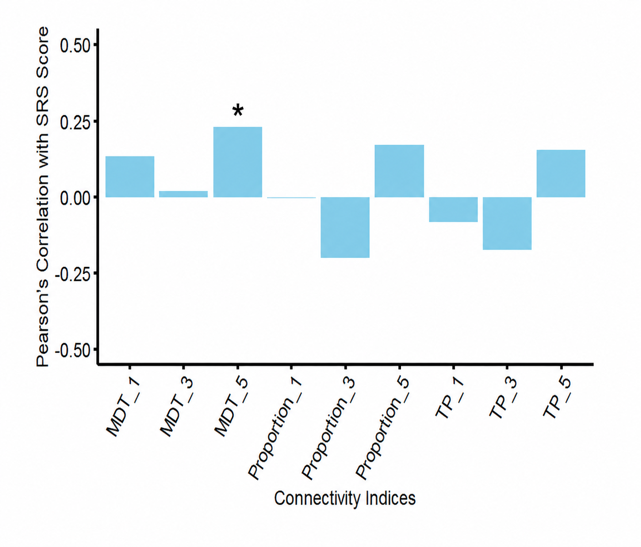

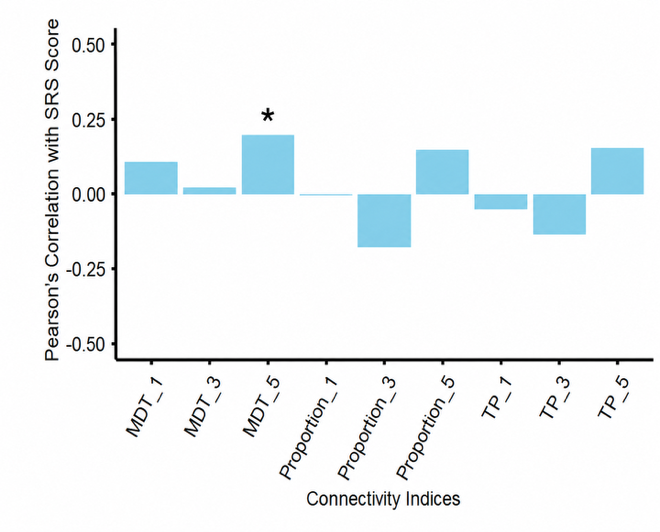

*Figure S3: Pearson’s Correlation analysis of all three connectivity indices with the SRS Total score. Left Panel shows the results for the Barrow + Leuven dataset; Right panel shows the results for the Barrow + Leuven + Indiana dataset. (All r  coefficients are between -.201 to 0.228). Only the correlation between the SRS total score and dwell time in the positively correlated state (MDT_5) was significant for both Barrow and Leuven combined ( r = 0.23, p = 0.038) and for the Barrow, Leuven, and Indiana combined (r = 0.19, p-value = 0.043).*

**Regression Analysis Results (Barrow + Leuven)**

| **Parameter Estimates** | | | | | | | |
| --- | --- | --- | --- | --- | --- | --- | --- |
|  | |  | **95% Wald Confidence Interval** | | **Hypothesis Test** | | |
| **Parameter** | **B** | **Std. Error** | **Lower** | **Upper** | **Wald Chi-Square** | **df** | **Sig.** |
| (Intercept) | 43.627 | 25.8037 | -6.947 | 94.202 | 2.859 | 1 | .091 |
| [Sample = Barrow] | 7.819 | 6.2543 | -4.440 | 20.077 | 1.563 | 1 | .211 |
| [Sample = Leuven] | 0^a^ | . | . | . | . | . | . |
| Age | -.285 | .2309 | -.738 | .167 | 1.528 | 1 | .216 |
| Full-scale IQ | -.096 | .2041 | -.496 | .304 | .222 | 1 | .638 |
| [Group = ASD] | 70.640 | 8.6445 | 53.697 | 87.583 | 66.776 | 1 | <.001 |
| [Group = TD] | 0^a^ | . | . | . | . | . | . |
| Proportion_1 | 9.209 | 32.4079 | -54.309 | 72.727 | .081 | 1 | .776 |
| [Group = ASD] * Proportion_1 | -46.042 | 44.8454 | -133.937 | 41.854 | 1.054 | 1 | .305 |
| [Group = TD] * Proportion_1 | 0^a^ | . | . | . | . | . | . |
| (Scale) | 549.411^b^ | 85.2851 | 405.289 | 744.783 |  |  |  |

Dependent Variable: SRS_TOTAL_RAW

Model: (Intercept), Sample, Age, Full_Scale_IQ, Group, Proportion_1, Group*Proportion_1

       a: Set to zero because this parameter is redundant.

       b: Maximum likelihood estimate.

      
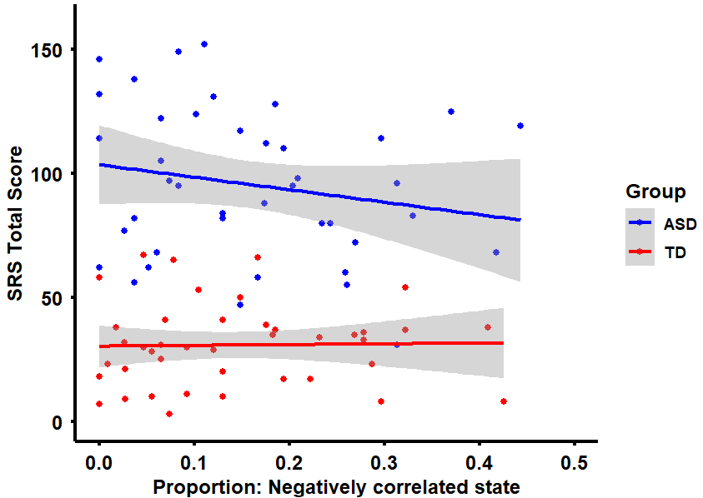

*Figure S4. The association of the proportion of windows with SRS total scores in the negatively correlated state. The Omnibus test was significant (Likelihood Ratio Chi-Square = 90.245, df = 6, p < 0.001, Pseudo R^2^ = 0.66). No significant interaction was observed.*

| **Parameter Estimates** | | | | | | | |
| --- | --- | --- | --- | --- | --- | --- | --- |
|  | |  | **95% Wald Confidence Interval** | | **Hypothesis Test** | | |
| **Parameter** | **B** | **Std. Error** | **Lower** | **Upper** | **Wald Chi-Square** | **df** | **Sig.** |
| (Intercept) | 35.557 | 25.9052 | -15.216 | 86.331 | 1.884 | 1 | .170 |
| [Sample = Barrow] | 9.684 | 5.7272 | -1.541 | 20.909 | 2.859 | 1 | .091 |
| [Sample = Leuven] | 0^a^ | . | . | . | . | . | . |
| Age | -.282 | .2268 | -.727 | .163 | 1.546 | 1 | .214 |
| Full_Scale_IQ | -.074 | .2041 | -.474 | .326 | .131 | 1 | .718 |
| [Group = ASD] | 88.909 | 15.4900 | 58.550 | 119.269 | 32.945 | 1 | <.001 |
| [Group = TD] | 0^a^ | . | . | . | . | . | . |
| Proportion_3 | 16.250 | 33.0116 | -48.452 | 80.951 | .242 | 1 | .623 |
| [Group = ASD] * Proportion_3 | -82.449 | 45.5149 | -171.657 | 6.758 | 3.281 | 1 | .070 |
| [Group = TD] * Proportion_3 | 0^a^ | . | . | . | . | . | . |
| (Scale) | 529.288^b^ | 82.1614 | 390.445 | 717.503 |  |  |  |

Dependent Variable: SRS_TOTAL_RAW

Model: (Intercept), Sample, Age, Full_Scale_IQ, Group, Proportion_3, Group*Proportion_3

       a: Set to zero because this parameter is redundant.

       b: Maximum likelihood estimate.

         
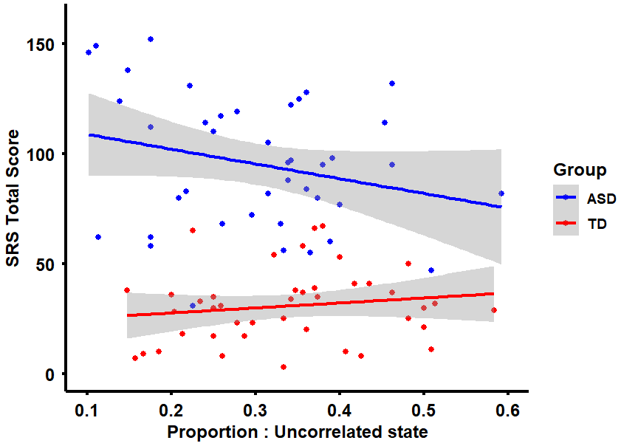

*Figure S5. The association of the proportion of windows with SRS total scores in the uncorrelated state. The Omnibus test was significant (Likelihood Ratio Chi-Square = 93.342, df = 6, p < 0.001, Pseudo R^2^ = 0.67). No significant interaction was observed.*

| **Parameter Estimates** | | | | | | | |
| --- | --- | --- | --- | --- | --- | --- | --- |
|  | |  | **95% Wald Confidence Interval** | | **Hypothesis Test** | | |
| **Parameter** | **B** | **Std. Error** | **Lower** | **Upper** | **Wald Chi-Square** | **df** | **Sig.** |
| (Intercept) | 39.409 | 25.0828 | -9.753 | 88.570 | 1.884 | 1 | .116 |
| [Sample = Barrow] | 7.036 | 5.7194 | -4.174 | 18.246 | 2.859 | 1 | .219 |
| [Sample = Leuven] | 0^a^ | . | . | . | . | . | . |
| Age | -.271 | .2235 | -.709 | .168 | 1.546 | 1 | .226 |
| Full_Scale_IQ | -.033 | .1996 | -.424 | .358 | .131 | 1 | .869 |
| [Group = ASD] | 48.967 | 8.8072 | 31.705 | 66.229 | 32.945 | 1 | <.001 |
| [Group = TD] | 0^a^ | . | . | . | . | . | . |
| Proportion_5 | -6.324 | 21.3413 | -48.152 | 35.504 | .242 | 1 | .767 |
| [Group = ASD] * Proportion_5 | 56.596 | 28.7124 | .321 | 112.871 | 3.281 | 1 | .049 |
| [Group = TD] * Proportion_5 | 0^a^ | . | . | . | . | . | . |
| (Scale) | 516.182^b^ | 80.1270 | 380.777 | 699.737 |  |  |  |

Dependent Variable: SRS_TOTAL_RAW

Model: (Intercept), Sample, Age, Full_Scale_IQ, Group, Proportion_5, Group*Proportion_5

       a: Set to zero because this parameter is redundant.

       b: Maximum likelihood estimate.

          
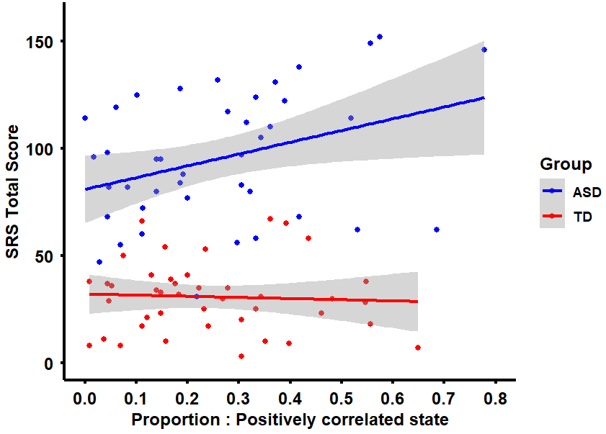

*Figure S6. The association of the proportion of windows with SRS total scores in the positively correlated state. The Omnibus test was significant (Likelihood Ratio Chi-Square = 95.423, df = 6, p < 0.001, Pseudo R^2^  = 0.68). A significant interaction was observed.*

| **Parameter Estimates** | | | | | | | |
| --- | --- | --- | --- | --- | --- | --- | --- |
|  | |  | **95% Wald Confidence Interval** | | **Hypothesis Test** | | |
| **Parameter** | **B** | **Std. Error** | **Lower** | **Upper** | **Wald Chi-Square** | **df** | **Sig.** |
| (Intercept) | 41.294 | 26.4115 | -10.472 | 93.060 | 2.444 | 1 | .118 |
| [Sample = Barrow] | 10.656 | 6.0134 | -1.130 | 22.442 | 3.140 | 1 | .076 |
| [Sample = Leuven] | 0^a^ | . | . | . | . | . | . |
| Age | -.320 | .2356 | -.782 | .142 | 1.844 | 1 | .174 |
| Full_Scale_IQ | -.072 | .2091 | -.482 | .338 | .119 | 1 | .730 |
| [Group = ASD] | 59.247 | 10.1486 | 39.356 | 79.138 | 34.082 | 1 | <.001 |
| [Group = TD] | 0^a^ | . | . | . | . | . | . |
| MDT_1 | .013 | 1.2876 | -2.511 | 2.537 | .000 | 1 | .992 |
| [Group = ASD] * MDT_1 | .727 | 1.6377 | -2.482 | 3.937 | .197 | 1 | .657 |
| [Group = TD] * MDT_1 | 0^a^ | . | . | . | . | . | . |
| (Scale) | 554.416^b^ | 86.0621 | 408.982 | 751.568 |  |  |  |

Dependent Variable: SRS_TOTAL_RAW

Model: (Intercept), Sample, Age, Full_Scale_IQ, Group, MDT_1, Group*MDT_1

       a: Set to zero because this parameter is redundant.

       b: Maximum likelihood estimate.

         
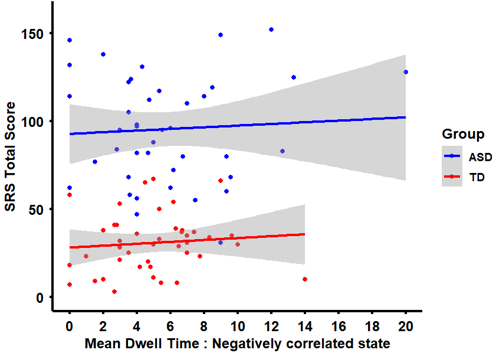

*Figure S7. The association of the MDT with SRS total scores in the negatively correlated state. The Omnibus test was significant (Likelihood Ratio Chi-Square = 89.492, df = 6, p < 0.001, Pseudo  R^2^ = 0.66). No significant interaction was observed.*

| **Parameter Estimates** | | | | | | | |
| --- | --- | --- | --- | --- | --- | --- | --- |
|  | |  | **95% Wald Confidence Interval** | | **Hypothesis Test** | | |
| **Parameter** | **B** | **Std. Error** | **Lower** | **Upper** | **Wald Chi-Square** | **df** | **Sig.** |
| (Intercept) | 48.600 | 26.5253 | -3.389 | 100.589 | 3.357 | 1 | .067 |
| [Sample = Barrow] | 10.159 | 6.3716 | -2.329 | 22.647 | 2.542 | 1 | .111 |
| [Sample = Leuven] | 0^a^ | . | . | . | . | . | . |
| Age | -.321 | .2367 | -.785 | .143 | 1.841 | 1 | .175 |
| Full_Scale_IQ | -.085 | .2103 | -.497 | .327 | .164 | 1 | .685 |
| [Group = ASD] | 55.603 | 17.1089 | 22.071 | 89.136 | 10.562 | 1 | .001 |
| [Group = TD] | 0^a^ | . | . | . | . | . | . |
| MDT_3 | -1.213 | 2.9093 | -6.915 | 4.489 | .174 | 1 | .677 |
| [Group = ASD] * MDT_3 | 1.758 | 3.6836 | -5.462 | 8.977 | .228 | 1 | .633 |
| [Group = TD] * MDT_3 | 0^a^ | . | . | . | . | . | . |
| (Scale) | 556.836^b^ | 86.4377 | 410.767 | 754.848 |  |  |  |

Dependent Variable: SRS_TOTAL_RAW

Model: (Intercept), Sample, Age, Full_Scale_IQ, Group, MDT_3, Group*MDT_3

       a: Set to zero because this parameter is redundant.

       b: Maximum likelihood estimate.

         
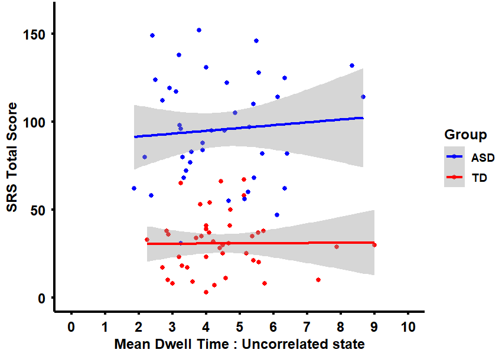

*Figure S8. The association of the MDT with SRS total scores in the uncorrelated state. The Omnibus test was significant (Likelihood Ratio Chi-Square = 89.131, df = 6, p < 0.001, Pseudo  R^2^ = 0.66). No significant interaction was observed.*

| **Parameter Estimates** | | | | | | | |
| --- | --- | --- | --- | --- | --- | --- | --- |
|  | |  | **95% Wald Confidence Interval** | | **Hypothesis Test** | | |
| **Parameter** | **B** | **Std. Error** | **Lower** | **Upper** | **Wald Chi-Square** | **df** | **Sig.** |
| (Intercept) | 42.978 | 26.0859 | -8.149 | 94.105 | 2.714 | 1 | .099 |
| [Sample = Barrow] | 7.350 | 5.8334 | -4.083 | 18.783 | 1.588 | 1 | .208 |
| [Sample = Leuven] | 0^a^ | . | . | . | . | . | . |
| Age | -.217 | .2294 | -.666 | .233 | .892 | 1 | .345 |
| Full_Scale_IQ | -.061 | .2022 | -.457 | .336 | .089 | 1 | .765 |
| [Group = ASD] | 48.596 | 9.9939 | 29.008 | 68.183 | 23.644 | 1 | <.001 |
| [Group = TD] | 0^a^ | . | . | . | . | . | . |
| MDT_5 | -.606 | 1.0752 | -2.713 | 1.501 | .318 | 1 | .573 |
| [Group = ASD] * MDT_5 | 2.118 | 1.2897 | -.410 | 4.645 | 2.696 | 1 | .101 |
| [Group = TD] * MDT_5 | 0^a^ | . | . | . | . | . | . |
| (Scale) | 528.920^b^ | 82.1044 | 390.174 | 717.005 |  |  |  |

Dependent Variable: SRS_TOTAL_RAW

Model: (Intercept), Sample, Age, Full_Scale_IQ, Group, MDT_5, Group*MDT_5

       a: Set to zero because this parameter is redundant.

       b: Maximum likelihood estimate.

         
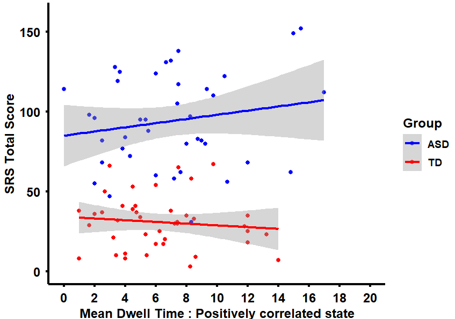

*Figure S9. The association of the MDT with SRS total scores in the positively correlated state. The Omnibus test was significant (Likelihood Ratio Chi-Square = 93.399, df = 6, p < 0.001, Pseudo  R^2^ = 0.67). No significant interaction was observed.*

| **Parameter Estimates** | | | | | | | |
| --- | --- | --- | --- | --- | --- | --- | --- |
|  | |  | **95% Wald Confidence Interval** | | **Hypothesis Test** | | |
| **Parameter** | **B** | **Std. Error** | **Lower** | **Upper** | **Wald Chi-Square** | **df** | **Sig.** |
| (Intercept) | 43.141 | 26.6458 | -9.084 | 95.366 | 2.621 | 1 | .105 |
| [Sample = Barrow] | 7.906 | 5.9200 | -3.697 | 19.509 | 1.783 | 1 | .182 |
| [Sample = Leuven] | 0^a^ | . | . | . | . | . | . |
| Age | -.305 | .2288 | -.753 | .144 | 1.772 | 1 | .183 |
| Full_Scale_IQ | -.061 | .2063 | -.466 | .343 | .089 | 1 | .766 |
| [Group = ASD] | 73.761 | 10.8854 | 52.427 | 95.096 | 45.917 | 1 | <.001 |
| [Group = TD] | 0^a^ | . | . | . | . | . | . |
| TP_1 | -17.839 | 64.2729 | -143.811 | 108.134 | .077 | 1 | .781 |
| [Group = ASD] * TP_1 | -109.895 | 102.1526 | -310.110 | 90.321 | 1.157 | 1 | .282 |
| [Group = TD] * TP_1 | 0^a^ | . | . | . | . | . | . |
| (Scale) | 541.446^b^ | 84.0487 | 399.413 | 733.985 |  |  |  |

Dependent Variable: SRS_TOTAL_RAW

Model: (Intercept), Sample, Age, Full_Scale_IQ, Group, TP_1, Group*TP_1

       a: Set to zero because this parameter is redundant.

       b: Maximum likelihood estimate.

 
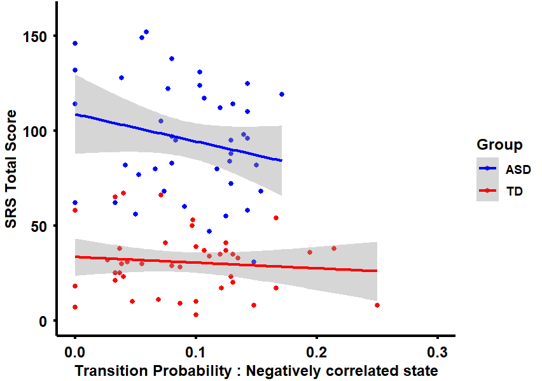

*Figure S10. The association of the transition probability with SRS total scores in the negatively correlated state. The Omnibus test was significant (Likelihood Ratio Chi-Square = 91.457, df = 6, p < 0.001, Pseudo R^2^ = 0.67). No significant interaction was observed.*

| **Parameter Estimates** | | | | | | | |
| --- | --- | --- | --- | --- | --- | --- | --- |
|  | |  | **95% Wald Confidence Interval** | | **Hypothesis Test** | | |
| **Parameter** | **B** | **Std. Error** | **Lower** | **Upper** | **Wald Chi-Square** | **df** | **Sig.** |
| (Intercept) | 27.664 | 33.5994 | -38.189 | 93.518 | .678 | 1 | .410 |
| [Sample = Barrow] | 5.966 | 5.7744 | -5.352 | 17.283 | 1.067 | 1 | .302 |
| [Sample = Leuven] | 0^a^ | . | . | . | . | . | . |
| Age | -.338 | .2232 | -.775 | .100 | 2.292 | 1 | .130 |
| Full_Scale_IQ | -.057 | .1985 | -.446 | .332 | .082 | 1 | .775 |
| [Group = ASD] | 130.054 | 32.0416 | 67.253 | 192.854 | 16.475 | 1 | <.001 |
| [Group = TD] | 0^a^ | . | . | . | . | . | . |
| TP_3 | 54.223 | 86.9037 | -116.105 | 224.551 | .389 | 1 | .533 |
| [Group = ASD] * TP_3 | -235.276 | 110.9512 | -452.736 | -17.816 | 4.497 | 1 | .034 |
| [Group = TD] * TP_3 | 0^a^ | . | . | . | . | . | . |
| (Scale) | 512.986^b^ | 79.6309 | 378.420 | 695.405 |  |  |  |

Dependent Variable: SRS_TOTAL_RAW

Model: (Intercept), Sample, Age, Full_Scale_IQ, Group, TP_3, Group*TP_3

       a: Set to zero because this parameter is redundant.

       b: Maximum likelihood estimate.

      
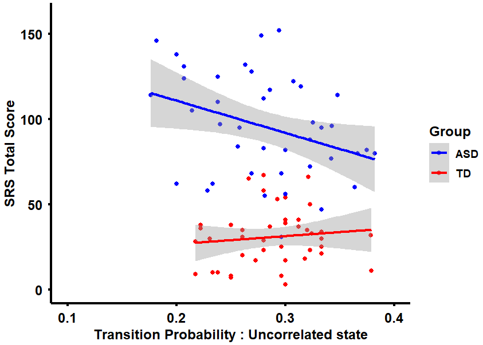

*Figure S11. The association of the transition probability with SRS total scores in the uncorrelated state. The Omnibus test was significant (Likelihood Ratio Chi-Square = 95.938, df = 6, p < 0.001, Pseudo R^2^ = 0.68). A significant interaction was observed.*

| **Parameter Estimates** | | | | | | | |
| --- | --- | --- | --- | --- | --- | --- | --- |
|  | |  | **95% Wald Confidence Interval** | | **Hypothesis Test** | | |
| **Parameter** | **B** | **Std. Error** | **Lower** | **Upper** | **Wald Chi-Square** | **df** | **Sig.** |
| (Intercept) | 34.119 | 25.0475 | -14.973 | 83.211 | 1.856 | 1 | .173 |
| [Sample = Barrow] | 4.634 | 5.7213 | -6.579 | 15.848 | .656 | 1 | .418 |
| [Sample = Leuven] | 0^a^ | . | . | . | . | . | . |
| Age | -.279 | .2174 | -.705 | .147 | 1.653 | 1 | .199 |
| Full_Scale_IQ | .032 | .1952 | -.351 | .414 | .026 | 1 | .871 |
| [Group = ASD] | 37.846 | 10.9491 | 16.386 | 59.306 | 11.948 | 1 | <.001 |
| [Group = TD] | 0^a^ | . | . | . | . | . | . |
| TP_5 | -11.426 | 49.1602 | -107.778 | 84.926 | .054 | 1 | .816 |
| [Group = ASD] * TP_5 | 178.898 | 66.6086 | 48.348 | 309.449 | 7.214 | 1 | .007 |
| [Group = TD] * TP_5 | 0^a^ | . | . | . | . | . | . |
| (Scale) | 484.180^b^ | 75.1593 | 357.170 | 656.355 |  |  |  |

Dependent Variable: SRS_TOTAL_RAW

Model: (Intercept), Sample, Age, Full_Scale_IQ, Group, TP_5, Group*TP_5

       a: Set to zero because this parameter is redundant.

       b: Maximum likelihood estimate.

       
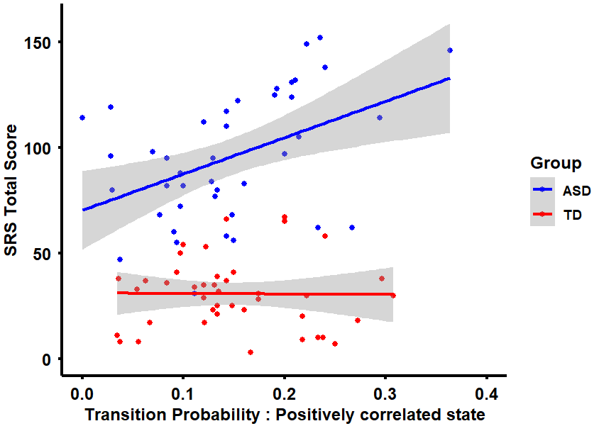

*Figure S12. The association of the transition probability with SRS total scores in the positively correlated state. The Omnibus test was significant (Likelihood Ratio Chi-Square = 100.735, df = 6, p < 0.001, Pseudo R^2^ = 0.70). A significant interaction was observed.*

**Regression Analysis Results (Barrow + Leuven + Indiana)**

| **Parameter Estimates** | | | | | | | |
| --- | --- | --- | --- | --- | --- | --- | --- |
|  | |  | **95% Wald Confidence Interval** | | **Hypothesis Test** | | |
| **Parameter** | **B** | **Std. Error** | **Lower** | **Upper** | **Wald Chi-Square** | **df** | **Sig.** |
| (Intercept) | 33.037 | 23.2706 | -12.572 | 78.647 | 2.016 | 1 | .156 |
| [Sample = Barrow] | 7.297 | 6.2837 | -5.019 | 19.613 | 1.349 | 1 | .246 |
| [Sample = Indiana] | 11.857 | 6.7725 | -1.417 | 25.131 | 3.065 | 1 | .080 |
| [Sample = Leuven] | 0^a^ | . | . | . | . | . | . |
| Age | -.235 | .2197 | -.665 | .196 | 1.140 | 1 | .286 |
| Full_Scale_IQ | -.015 | .1861 | -.379 | .350 | .006 | 1 | .938 |
| [Group = ASD] | 71.689 | 8.0049 | 56.000 | 87.378 | 80.204 | 1 | <.001 |
| [Group = TD] | 0^a^ | . | . | . | . | . | . |
| Proportion_1 | 17.001 | 28.4774 | -38.814 | 72.815 | .356 | 1 | .551 |
| [Group = ASD] * Proportion_1 | -61.580 | 39.5080 | -139.015 | 15.854 | 2.429 | 1 | .119 |
| [Group = TD] * Proportion_1 | 0^a^ | . | . | . | . | . | . |
| (Scale) | 597.259^b^ | 80.9030 | 457.996 | 778.868 |  |  |  |

Dependent Variable: SRS_TOTAL_RAW

Model: (Intercept), Sample, Age, Full_Scale_IQ, Group, Proportion_1, Group*Proportion_1

       a: Set to zero because this parameter is redundant.

       b: Maximum likelihood estimate.

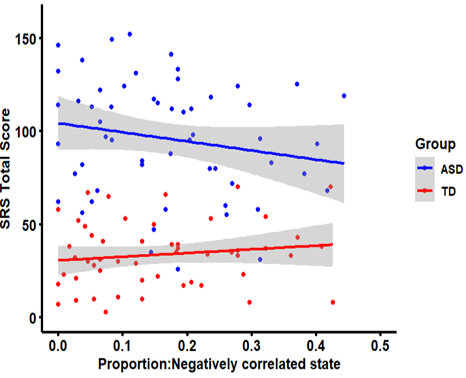

*Figure S13. The association of the proportion of windows with SRS total scores in the negatively correlated state. The Omnibus test was significant (Likelihood Ratio Chi-Square = 108.176, df = 7, p < 0.001, Pseudo R^2^ = 0.63). No significant interaction was observed.*

| **Parameter Estimates** | | | | | | | |
| --- | --- | --- | --- | --- | --- | --- | --- |
|  | |  | **95% Wald Confidence Interval** | | **Hypothesis Test** | | |
| **Parameter** | **B** | **Std. Error** | **Lower** | **Upper** | **Wald Chi-Square** | **df** | **Sig.** |
| (Intercept) | 29.338 | 23.7995 | -17.308 | 75.985 | 1.520 | 1 | .218 |
| [Sample = Barrow] | 9.049 | 5.9832 | -2.678 | 20.776 | 2.287 | 1 | .130 |
| [Sample = Indiana] | 14.115 | 6.7048 | .974 | 27.256 | 4.432 | 1 | .035 |
| [Sample = Leuven] | 0^a^ | . | . | . | . | . | . |
| Age | -.179 | .2201 | -.611 | .252 | .663 | 1 | .416 |
| Full_Scale_IQ | -.008 | .1874 | -.376 | .359 | .002 | 1 | .964 |
| [Group = ASD] | 83.848 | 15.0983 | 54.256 | 113.440 | 30.841 | 1 | <.001 |
| [Group = TD] | 0^a^ | . | . | . | . | . | . |
| Proportion_3 | 7.919 | 31.8923 | -54.588 | 70.427 | .062 | 1 | .804 |
| [Group = ASD] * Proportion_3 | -71.400 | 44.3568 | -158.338 | 15.538 | 2.591 | 1 | .107 |
| [Group = TD] * Proportion_3 | 0^a^ | . | . | . | . | . | . |
| (Scale) | 589.650^b^ | 79.8723 | 452.161 | 768.945 |  |  |  |

Dependent Variable: SRS_TOTAL_RAW

Model: (Intercept), Sample, Age, Full_Scale_IQ, Group, Proportion_3, Group*Proportion_3

       a: Set to zero because this parameter is redundant.

       b: Maximum likelihood estimate.

      
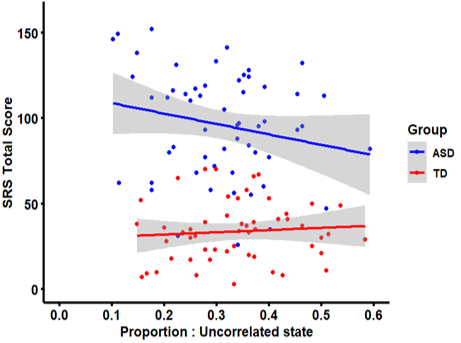

*Figure S14. The association of the proportion of windows with SRS total scores in the uncorrelated state. The Omnibus test was significant (Likelihood Ratio Chi-Square = 109.573, df = 7, p < 0.001, Pseudo R^2^ = 0.63). No significant interaction was observed.*

| **Parameter Estimates** | | | | | | | |
| --- | --- | --- | --- | --- | --- | --- | --- |
|  | |  | **95% Wald Confidence Interval** | | **Hypothesis Test** | | |
| **Parameter** | **B** | **Std. Error** | **Lower** | **Upper** | **Wald Chi-Square** | **df** | **Sig.** |
| (Intercept) | 30.649 | 22.8221 | -14.081 | 75.379 | 1.804 | 1 | .179 |
| [Sample = Barrow] | 6.204 | 5.9316 | -5.421 | 17.830 | 1.094 | 1 | .296 |
| [Sample = Indiana] | 12.171 | 6.5678 | -.702 | 25.044 | 3.434 | 1 | .064 |
| [Sample = Leuven] | 0^a^ | . | . | . | . | . | . |
| Age | -.191 | .2144 | -.611 | .229 | .792 | 1 | .374 |
| Full_Scale_IQ | .040 | .1830 | -.318 | .399 | .049 | 1 | .825 |
| [Group = ASD] | 45.841 | 7.9141 | 30.329 | 61.352 | 33.550 | 1 | <.001 |
| [Group = TD] | 0^a^ | . | . | . | . | . | . |
| Proportion_5 | -8.418 | 19.6912 | -47.012 | 30.176 | .183 | 1 | .669 |
| [Group = ASD] * Proportion_5 | 64.188 | 27.0023 | 11.264 | 117.111 | 5.651 | 1 | .017 |
| [Group = TD] * Proportion_5 | 0^a^ | . | . | . | . | . | . |
| (Scale) | 566.398^b^ | 76.7227 | 434.331 | 738.624 |  |  |  |

Dependent Variable: SRS_TOTAL_RAW

Model: (Intercept), Sample, Age, Full_Scale_IQ, Group, Proportion_5, Group*Proportion_5

       a: Set to zero because this parameter is redundant.

       b: Maximum likelihood estimate.

       
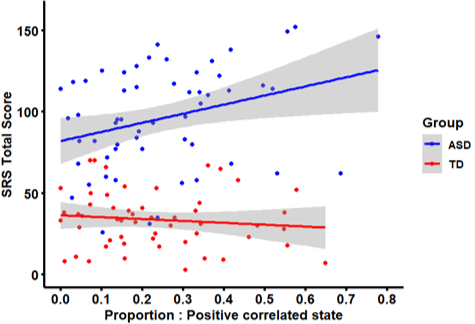

*Figure S15. The association of the proportion of windows with SRS total scores in the positively correlated state. The Omnibus test was significant (Likelihood Ratio Chi-Square = 113.959, df = 7, p < 0.001, Pseudo R^2^ = 0.65). A significant interaction was observed.*

| **Parameter Estimates** | | | | | | | |
| --- | --- | --- | --- | --- | --- | --- | --- |
|  | |  | **95% Wald Confidence Interval** | | **Hypothesis Test** | | |
| **Parameter** | **B** | **Std. Error** | **Lower** | **Upper** | **Wald Chi-Square** | **df** | **Sig.** |
| (Intercept) | 31.298 | 24.0397 | -15.819 | 78.415 | 1.695 | 1 | .193 |
| [Sample = Barrow] | 9.646 | 6.1855 | -2.478 | 21.769 | 2.432 | 1 | .119 |
| [Sample = Indiana] | 12.816 | 6.9429 | -.792 | 26.424 | 3.408 | 1 | .065 |
| [Sample = Leuven] | 0^a^ | . | . | . | . | . | . |
| Age | -.234 | .2253 | -.676 | .208 | 1.079 | 1 | .299 |
| Full_Scale_IQ | -.009 | .1902 | -.381 | .364 | .002 | 1 | .963 |
| [Group = ASD] | 60.513 | 9.2344 | 42.413 | 78.612 | 42.941 | 1 | <.001 |
| [Group = TD] | 0^a^ | . | . | . | . | . | . |
| MDT_1 | .424 | 1.0599 | -1.653 | 2.502 | .160 | 1 | .689 |
| [Group = ASD] * MDT_1 | .156 | 1.4100 | -2.607 | 2.920 | .012 | 1 | .912 |
| [Group = TD] * MDT_1 | 0^a^ | . | . | . | . | . | . |
| (Scale) | 609.497^b^ | 82.5607 | 467.380 | 794.828 |  |  |  |

Dependent Variable: SRS_TOTAL_RAW

Model: (Intercept), Sample, Age, Full_Scale_IQ, Group, MDT_1, Group*MDT_1

       a: Set to zero because this parameter is redundant.

       b: Maximum likelihood estimate.

     
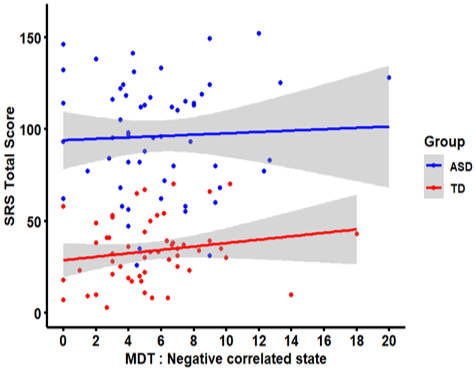

*Figure S16. The association of the MDT with SRS total scores in the negatively correlated state. The Omnibus test was significant (Likelihood Ratio Chi-Square = 105.965, df = 7, p < 0.001, Pseudo R^2^ = 0.62). No significant interaction was observed.*

| **Parameter Estimates** | | | | | | | |
| --- | --- | --- | --- | --- | --- | --- | --- |
|  | |  | **95% Wald Confidence Interval** | | **Hypothesis Test** | | |
| **Parameter** | **B** | **Std. Error** | **Lower** | **Upper** | **Wald Chi-Square** | **df** | **Sig.** |
| (Intercept) | 41.407 | 24.2951 | -6.211 | 89.024 | 2.905 | 1 | .088 |
| [Sample = Barrow] | 9.166 | 6.4060 | -3.389 | 21.722 | 2.048 | 1 | .152 |
| [Sample = Indiana] | 12.771 | 6.8833 | -.720 | 26.262 | 3.442 | 1 | .064 |
| [Sample = Leuven] | 0^a^ | . | . | . | . | . | . |
| Age | -.265 | .2253 | -.707 | .176 | 1.388 | 1 | .239 |
| Full_Scale_IQ | -.013 | .1897 | -.384 | .359 | .004 | 1 | .947 |
| [Group = ASD] | 48.646 | 15.6055 | 18.060 | 79.233 | 9.717 | 1 | .002 |
| [Group = TD] | 0^a^ | . | . | . | . | . | . |
| MDT_3 | -1.414 | 2.5620 | -6.435 | 3.608 | .305 | 1 | .581 |
| [Group = ASD] * MDT_3 | 2.936 | 3.3835 | -3.696 | 9.568 | .753 | 1 | .386 |
| [Group = TD] * MDT_3 | 0^a^ | . | . | . | . | . | . |
| (Scale) | 608.440^b^ | 82.4175 | 466.570 | 793.449 |  |  |  |

Dependent Variable: SRS_TOTAL_RAW

Model: (Intercept), Sample, Age, Full_Scale_IQ, Group, MDT_3, Group*MDT_3

       a: Set to zero because this parameter is redundant.

       b: Maximum likelihood estimate.

        
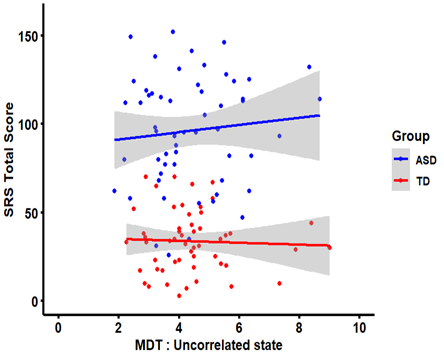

*Figure S17. The association of the MDT with SRS total scores in the uncorrelated state. The Omnibus test was significant (Likelihood Ratio Chi-Square = 106.154, df = 7, p < 0.001, Pseudo R^2^ = 0.62). No significant interaction was observed.*

| **Parameter Estimates** | | | | | | | |
| --- | --- | --- | --- | --- | --- | --- | --- |
|  | |  | **95% Wald Confidence Interval** | | **Hypothesis Test** | | |
| **Parameter** | **B** | **Std. Error** | **Lower** | **Upper** | **Wald Chi-Square** | **df** | **Sig.** |
| (Intercept) | 37.049 | 23.9227 | -9.839 | 83.937 | 2.398 | 1 | .121 |
| [Sample = Barrow] | 7.145 | 6.0755 | -4.763 | 19.053 | 1.383 | 1 | .240 |
| [Sample = Indiana] | 12.163 | 6.7018 | -.972 | 25.298 | 3.294 | 1 | .070 |
| [Sample = Leuven] | 0^a^ | . | . | . | . | . | . |
| Age | -.163 | .2209 | -.596 | .270 | .544 | 1 | .461 |
| Full_Scale_IQ | -.010 | .1867 | -.376 | .356 | .003 | 1 | .956 |
| [Group = ASD] | 47.560 | 9.1795 | 29.568 | 65.551 | 26.844 | 1 | <.001 |
| [Group = TD] | 0^a^ | . | . | . | . | . | . |
| MDT_5 | -.628 | .9849 | -2.558 | 1.302 | .407 | 1 | .524 |
| [Group = ASD] * MDT_5 | 2.024 | 1.2031 | -.334 | 4.382 | 2.831 | 1 | .092 |
| [Group = TD] * MDT_5 | 0^a^ | . | . | . | . | . | . |
| (Scale) | 589.334^b^ | 79.8295 | 451.919 | 768.533 |  |  |  |

Dependent Variable: SRS_TOTAL_RAW

Model: (Intercept), Sample, Age, Full_Scale_IQ, Group, MDT_5, Group*MDT_5

       a: Set to zero because this parameter is redundant.

       b: Maximum likelihood estimate.

      
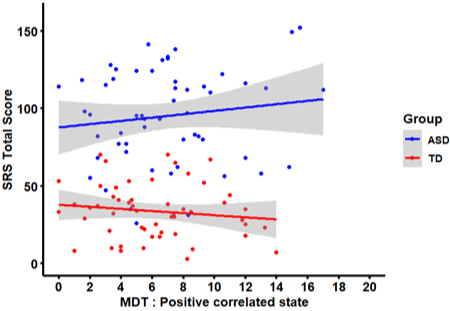

*Figure S18. The association of the MDT with SRS total scores in the positively correlated state. The Omnibus test was significant (Likelihood Ratio Chi-Square = 109.632, df = 7, p < 0.001, Pseudo R^2^ = 0.63). No significant interaction was observed.*

| **Parameter Estimates** | | | | | | | |
| --- | --- | --- | --- | --- | --- | --- | --- |
|  | |  | **95% Wald Confidence Interval** | | **Hypothesis Test** | | |
| **Parameter** | **B** | **Std. Error** | **Lower** | **Upper** | **Wald Chi-Square** | **df** | **Sig.** |
| (Intercept) | 34.272 | 23.6763 | -12.133 | 80.676 | 2.095 | 1 | .148 |
| [Sample = Barrow] | 8.381 | 6.1139 | -3.602 | 20.364 | 1.879 | 1 | .170 |
| [Sample = Indiana] | 12.945 | 6.7626 | -.309 | 26.200 | 3.664 | 1 | .056 |
| [Sample = Leuven] | 0^a^ | . | . | . | . | . | . |
| Age | -.264 | .2220 | -.699 | .171 | 1.414 | 1 | .234 |
| Full_Scale_IQ | .002 | .1886 | -.367 | .372 | .000 | 1 | .991 |
| [Group = ASD] | 69.726 | 9.8013 | 50.516 | 88.936 | 50.608 | 1 | <.001 |
| [Group = TD] | 0^a^ | . | . | . | . | . | . |
| TP_1 | -4.806 | 58.7519 | -119.957 | 110.346 | .007 | 1 | .935 |
| [Group = ASD] * TP_1 | -84.997 | 88.8113 | -259.063 | 89.070 | .916 | 1 | .339 |
| [Group = TD] * TP_1 | 0^a^ | . | . | . | . | . | . |
| (Scale) | 603.108^b^ | 81.6953 | 462.481 | 786.496 |  |  |  |

Dependent Variable: SRS_TOTAL_RAW

Model: (Intercept), Sample, Age, Full_Scale_IQ, Group, TP_1, Group*TP_1

       a: Set to zero because this parameter is redundant.

       b: Maximum likelihood estimate.

       
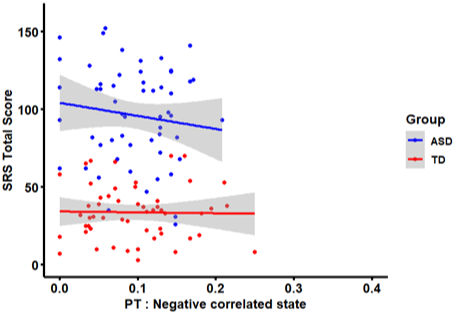

*Figure S19. The association of the transition probability with SRS total scores in the negatively correlated state. The Omnibus test was significant (Likelihood Ratio Chi-Square = 107.113, df = 7, p < 0.001, Pseudo R^2^ = 0.62). A significant interaction was not observed.*

| **Parameter Estimates** | | | | | | | |
| --- | --- | --- | --- | --- | --- | --- | --- |
|  | |  | **95% Wald Confidence Interval** | | **Hypothesis Test** | | |
| **Parameter** | **B** | **Std. Error** | **Lower** | **Upper** | **Wald Chi-Square** | **df** | **Sig.** |
| (Intercept) | 11.211 | 30.6483 | -48.858 | 71.281 | .134 | 1 | .715 |
| [Sample = Barrow] | 4.607 | 5.9990 | -7.151 | 16.365 | .590 | 1 | .443 |
| [Sample = Indiana] | 12.082 | 6.6160 | -.885 | 25.049 | 3.335 | 1 | .068 |
| [Sample = Leuven] | 0^a^ | . | . | . | . | . | . |
| Age | -.195 | .2134 | -.613 | .223 | .834 | 1 | .361 |
| Full_Scale_IQ | .067 | .1833 | -.292 | .427 | .135 | 1 | .713 |
| [Group = ASD] | 134.283 | 28.8889 | 77.662 | 190.904 | 21.606 | 1 | <.001 |
| [Group = TD] | 0^a^ | . | . | . | . | . | . |
| TP_3 | 52.353 | 75.2836 | -95.200 | 199.907 | .484 | 1 | .487 |
| [Group = ASD] * TP_3 | -249.712 | 97.3089 | -440.434 | -58.990 | 6.585 | 1 | .010 |
| [Group = TD] * TP_3 | 0^a^ | . | . | . | . | . | . |
| (Scale) | 561.260^b^ | 76.0266 | 430.391 | 731.923 |  |  |  |

Dependent Variable: SRS_TOTAL_RAW

Model: (Intercept), Sample, Age, Full_Scale_IQ, Group, TP_3, Group*TP_3

       a: Set to zero because this parameter is redundant.

       b: Maximum likelihood estimate.

      
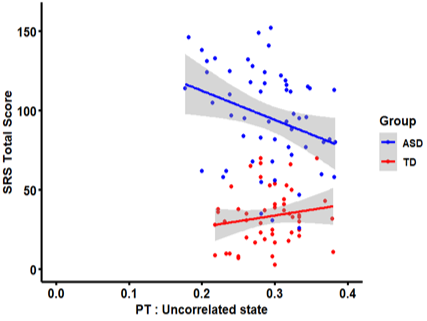

*Figure 20. The association of the transition probability with SRS total scores in the uncorrelated state. The Omnibus test was significant (Likelihood Ratio Chi-Square = 114.952, df = 7, p < 0.001, Pseudo R^2^ = 0.65). A significant interaction was observed.*

| **Parameter Estimates** | | | | | | | |
| --- | --- | --- | --- | --- | --- | --- | --- |
|  | |  | **95% Wald Confidence Interval** | | **Hypothesis Test** | | |
| **Parameter** | **B** | **Std. Error** | **Lower** | **Upper** | **Wald Chi-Square** | **df** | **Sig.** |
| (Intercept) | 27.322 | 22.5474 | -16.870 | 71.514 | 1.468 | 1 | .226 |
| [Sample = Barrow] | 3.958 | 5.8673 | -7.542 | 15.457 | .455 | 1 | .500 |
| [Sample = Indiana] | 10.083 | 6.4042 | -2.469 | 22.635 | 2.479 | 1 | .115 |
| [Sample = Leuven] | 0^a^ | . | . | . | . | . | . |
| Age | -.231 | .2073 | -.638 | .175 | 1.245 | 1 | .264 |
| Full_Scale_IQ | .100 | .1784 | -.250 | .450 | .314 | 1 | .575 |
| [Group = ASD] | 33.366 | 9.5966 | 14.557 | 52.175 | 12.089 | 1 | <.001 |
| [Group = TD] | 0^a^ | . | . | . | . | . | . |
| TP_5 | -18.906 | 44.1268 | -105.393 | 67.581 | .184 | 1 | .668 |
| [Group = ASD] * TP_5 | 201.534 | 61.3220 | 81.345 | 321.723 | 10.801 | 1 | .001 |
| [Group = TD] * TP_5 | 0^a^ | . | . | . | . | . | . |
| (Scale) | 530.720^b^ | 71.8898 | 406.972 | 692.097 |  |  |  |

Dependent Variable: SRS_TOTAL_RAW

Model: (Intercept), Sample, Age, Full_Scale_IQ, Group, TP_5, Group*TP_5

       a: Set to zero because this parameter is redundant.

       b: Maximum likelihood estimate.

       
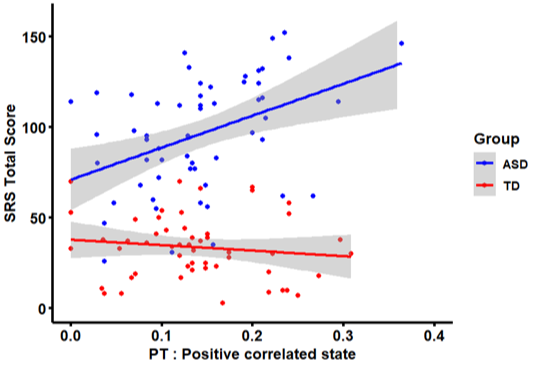

*Figure S21. The association of the transition probability with SRS total scores in the positively correlated state. The Omnibus test was significant (Likelihood Ratio Chi-Square = 121.05, df = 7, p < 0.001, Pseudo R^2^ = 0.67). A significant interaction was observed.*

**REFERENCES (Supplementary Material)**

1. Alaerts, K., Woolley, D. G., Steyaert, J., Di Martino, A., Swinnen, S. P., & Wenderoth, N. (2014). Underconnectivity of the superior temporal sulcus predicts emotion recognition deficits in autism. *Social cognitive and affective neuroscience*, 9(10), 1589–1600. <https://doi.org/10.1093/scan/nst156>
2. Behzadi, Y., Restom, K., Liau, J. & Liu, T. T. (2007). A Component Based Noise Correction Method (CompCor) for BOLD and Perfusion Based fMRI. *NeuroImage*, 37(1), 90-101. <https://doi.org/10.1016/j.neuroimage.2007.04.042>
3. Díez-Cirarda, M., Strafella, A. P., Kim, J., Peña, J., Ojeda, N., Cabrera-Zubizarreta, A. & Ibarretxe-Bilbao, N. (2018). Dynamic functional connectivity in Parkinson’s disease patients with mild cognitive impairment and normal cognition. *NeuroImage: Clinical*, 17, 847-855. <https://doi.org/10.1016/j.nicl.2017.12.013>
4. Kaiser, R. H., Whitfield-Gabrieli, S., Dillon, D. G., Goer, F., Beltzer M., Minkel, J., Smoski, M., Dichter, and G., Pizzagalli, D. A. (2016). Dynamic resting-state functional connectivity in major depression. *Neuropsychopharmacology*, 41, 1822-1830. <https://doi.org/10.1038/npp.2015.352>
5. Wylie, K. P., Tregellas, J. R., Bear, J. J.  Legget, K. T. (2020). Autism Spectrum Disorder Symptoms are Associated with Connectivity Between Large‑Scale Neural Networks and Brain Regions Involved in Social Processing. *Journal of Autism and Developmental Disorders*, 50(8), 2765-2778. <https://doi.org/10.1007/s10803-020-04383-w>
